# CD40 agonism and epigenetic reprogramming enhance immunotherapy response in high-risk neuroblastoma

**DOI:** 10.64898/2026.12.07.772100

**Authors:** Anqi Gao, Sabrina N. Reinthaler, Arika S. Feils, Alexa R Heaton, Xander Neal, Gavin J. Fredericks, Simon Boyenga, Joel A. Matthews, Nathan Tedjakusuma, Aadil Ahmad, Natalie B. Winn, Alina A. Hampton, Megan Nielsen, Eleanor Kennedy, Kaia Heimstreet, Nikolai P. Hess, Ankita Shahi, Mildred A.R. Felder, Chen Buxbaum, Yuval Shaked, Melissa C. Skala, Huy Q. Dinh, Alexander L. Rakhmilevich, Paul M. Sondel, Amy K. Erbe

## Abstract

High-risk neuroblastoma remains a leading cause of pediatric cancer mortality despite anti-GD2 immunotherapy, owing in part to poor immunogenicity, defective antigen presentation, and an immunosuppressive tumor microenvironment. Here, we investigated whether CD40 agonism and epigenetic reprogramming could overcome mechanisms of immune resistance in high-risk neuroblastoma. In syngeneic flank and orthotopic high-risk neuroblastoma models, CD40 agonism augmented the antitumor activity of anti-GD2 therapy, while the addition of the DNA methyltransferase inhibitor guadecitabine and the histone deacetylase inhibitor entinostat further improved tumor control and survival. These epigenetic modifier inhibitors restored tumor expression of antigen-processing machinery and MHC-I in murine and human neuroblastoma models, consistent with reversal of immune-evasion programs. Single-cell transcriptomics, ex vivo live-tissue metabolic imaging, and flow cytometric analyses revealed extensive remodeling of tumor, stromal, and immune compartments, including shifts in tumor-cell states, fibroblast composition, extracellular matrix organization, and myeloid-cell activation programs. These changes were accompanied by broad metabolic reprogramming and preceded the delayed accumulation of activated, cytotoxic CD8^+^ T-cells, which were required for therapeutic efficacy. Collectively, these findings identify epigenetic reprogramming as a strategy that restores tumor immunogenicity and promotes coordinated changes across the tumor microenvironment, supporting enhanced anti-GD2/CD40-based immunotherapy in high-risk neuroblastoma.

## INTRODUCTION

High-risk neuroblastoma (HR-NBL) is an immunologically “cold” pediatric cancer characterized by MYCN amplification, limited antitumor immune infiltration, abundant immunosuppressive myeloid populations, and low-to-absent major histocompatibility complex class I (MHC-I) expression.^1, 2^ Incorporation of the anti-GD2 monoclonal antibody (aGD2), dinutuximab, into the standard of care has improved survival; however, ∼50% of patients ultimately experience relapsed or refractory disease, for which outcomes remain poor.^3, 4^ A major challenge is that HR-NBL elicits limited adaptive immune response and fails to generate durable antitumor immunity.

Although aGD2 therapy successfully engages innate immune effectors, including macrophages and natural killer (NK) cells, its ability to generate sustained T-cell-mediated antitumor immunity is limited.^4, 5, 6^ Low MHC-I expression restricts CD8 T-cell recognition, while tumor-associated macrophages (TAMs) and other suppressive myeloid populations dampen immune activation.^7, 8^ Consequently, therapeutic strategies that both relieve immune suppression and enhance tumor susceptibility to immune-mediated elimination may improve the magnitude and durability of antitumor responses.

CD40 is expressed on myeloid cells, including macrophages and dendritic cells (DCs), where agonistic CD40 antibodies (aCD40) can promote myeloid reprogramming, antigen presentation, and T-cell priming.^9, 10, 11, 12^ However, even robust T-cell activation may be insufficient when tumor cells exhibit an immune-evasive phenotype, including lack of MHC-I expression. Epigenetic dysregulation contributes to immune evasion in HR-NBL through suppression of genes involved in immune recognition, inflammatory signaling, cellular metabolism, and tumor control.^13, 14^ In some settings, epigenetic modifier inhibitors (EMis) can reverse these programs, restore MHC-I expression, and enhance immune responsiveness.^14, 15, 16^ DNA methyltransferase inhibitors and histone deacetylase inhibitors act through complementary mechanisms to relieve transcriptional repression, providing a rationale for combined epigenetic targeting.

Here, we investigated whether CD40 agonism and epigenetic reprogramming could overcome immune-evasion programs that limit responsiveness to immunotherapy in HR-NBL. Using the DNA methyltransferase inhibitor (DNMTi), guadecitabine, and the histone deacetylase inhibitor (HDACi), entinostat, we demonstrate that EMis increase tumor immunogenicity and induce coordinated transcriptional and metabolic changes across tumor, stromal, and immune compartments of the tumor microenvironment (TME). These changes are accompanied by extensive extracellular matrix reorganization and depletion of proliferative and mesenchymal tumor-cell states and occur before the delayed accumulation and activation of cytotoxic CD8 T-cells associated with enhanced antitumor efficacy in syngeneic HR-NBL models. Together, these findings support a model in which CD40-mediated immune activation and epigenetic reprogramming cooperatively overcome mechanisms of immune resistance by restoring tumor immunogenicity and reshaping the HR-NBL ecosystem.

## RESULTS

### CD40 agonism augments anti-GD2-mediated antitumor immunity in HR-NBL

The translationally relevant murine HR-NBL cell line 9464D, derived from Th-MYCN mice, exhibits bimodal MHC-I expression.^17, 18^ We generated GD2-expressing variants that either retained or lacked interferon-gamma (IFN-γ)-inducible MHC-I expression (**Extended Data Fig. 1**).^19, 20^ Mice bearing 9464D/GD2^+^/MHC-I flank tumors were treated with aGD2, aCD40, or both monoclonal antibodies (mAbs) (**Fig. 1A**). aGD2 alone was ineffective, whereas aCD40 provided antitumor activity. The combination of aGD2+aCD40 resulted in more tumor-free mice than any other treatment group (**Fig. 1B**). Single-cell RNA sequencing (scRNA-seq) identified 10 distinct immune cell clusters defined by canonical lineage marker genes (**Fig. 1C; Extended Data Fig. 2A**). Treatment with aGD2+aCD40 increased overall immune cell infiltration (**Fig. 1C**), including certain myeloid (**Fig. 1D**), T, and NK cell populations (**Fig. 1E**).

**Figure 1.**
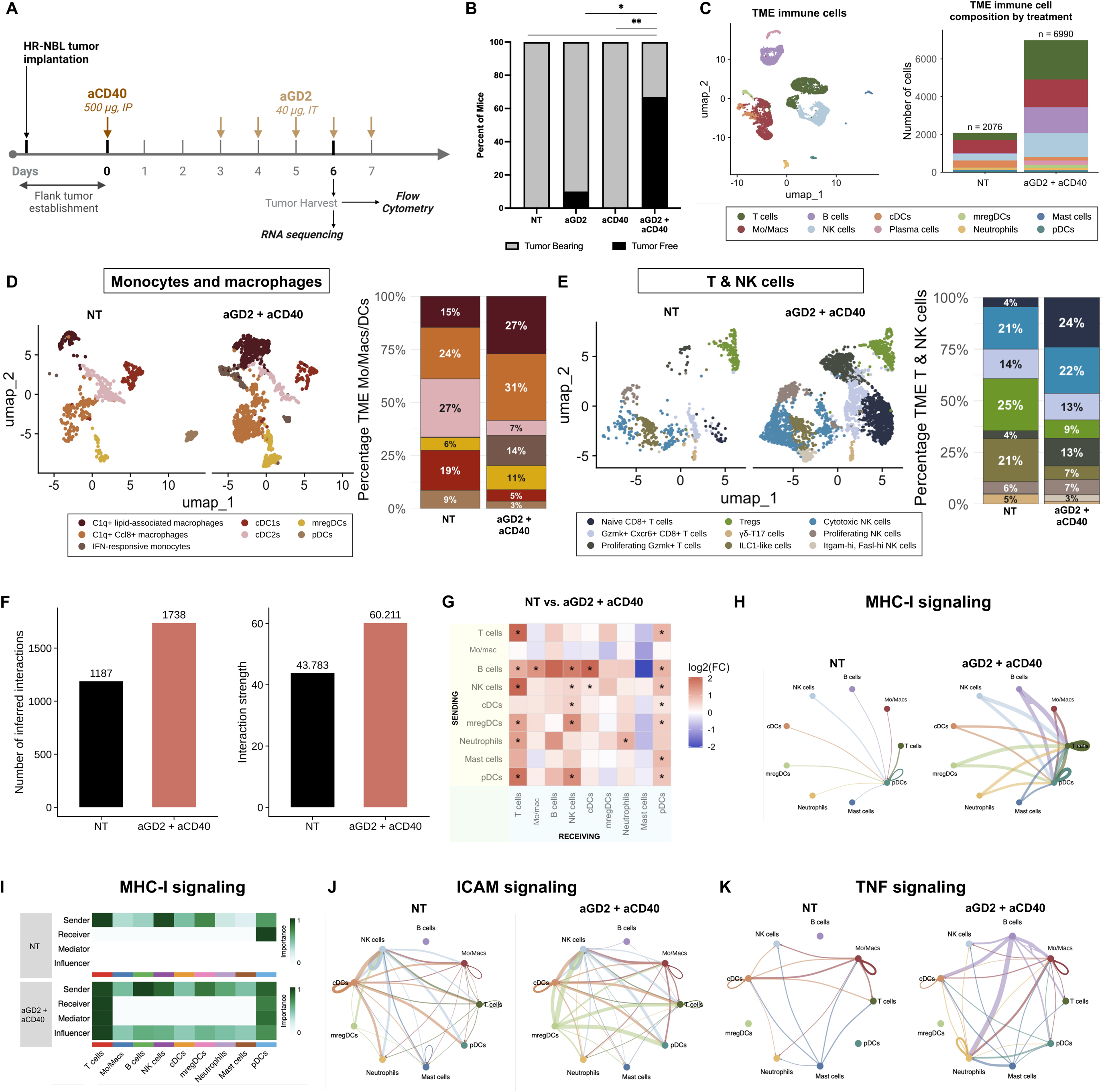
CD40 agonism enhances anti-GD2-mediated immune infiltration and predicted immune-cell communication in NBL. **A)** Treatment schema for mice bearing 9464D/GD2 /MHC-I flank tumors treated with aGD2, aCD40, or the combination. Tumors were harvested for scRNA-seq at the indicated time point. **B)** Tumor response at day 40 following treatment with aGD2, aCD40, or the combination. More mice were tumor free following treatment with aGD2+aCD40 than in untreated, aGD2-treated, or aCD40-treated groups. **C)** UMAP visualization of tumor-infiltrating immune cells identified by scRNA-seq, colored by cell type (left), and stacked bar plot of the number and cell-type composition of immune cells recovered from untreated (NT; n = 2,076 cells) and aGD2+aCD40-treated (n= 6,990 cells) tumors (right). **D,E)** UMAP visualization and relative abundance of myeloid (**D**) and T/NK cells (**E**) subpopulations. **F)** CellChat analysis of predicted intercellular communication among tumor-infiltrating immune populations, showing an increased number of inferred ligand-receptor interactions (left) and greater overall interaction strength (right) following aGD2+aCD40 treatment compared with untreated tumors. **G)** Heatmap of the log fold change in summed communication probability between each ligand-expressing (sending) and receptor-expressing (receiving) population in aGD2+aCD40-treated versus untreated tumors. Red indicates increased and blue indicates decreased signaling with treatment. Asterisks (*) denote sender-receiver pairs with a statistically significant difference between conditions (paired Wilcoxon signed-rank test across ligand-receptor pairs, requiring at least five informative pairs; Benjamini-Hochberg-adjusted P < 0.05). **H,I)** MHC-I-associated signaling network (**H**) and network-centrality analysis (**I**). **J,K)** ICAM-associated (**J**) and TNF-associated (**K**) signaling networks. n=10-12 pooled tumors/group.

CellChat analysis inferred extensive intercellular communication among immune cell subsets in both untreated and treated tumors, with both the number of inferred interactions and the overall interaction strength increasing following treatment (**Fig. 1F,G; Extended Data Fig. 2B,C**). Notably, aGD2+aCD40 expanded MHC-I-associated communication networks across multiple immune cell populations, including monocytes/macrophages (mo/macs), DC subsets, B cells, NK cells, and T-cells, consistent with enhanced antigen-presentation-associated crosstalk throughout the TME (**Fig. 1H,I**). Pathway-level networks showed a corresponding broadening of MHC-II and IFN-II signaling with treatment, whereas CCL, CXCL and SPP1 networks were inferred in both conditions (**Extended Data Fig. 2F-J**). At the ligand-receptor level, the increase in MHC-I-associated signaling to CD8 T-cells was contributed by NK cells and plasmacytoid DCs (pDCs; **Extended Data Fig. 2D**), with conventional DCs (**cDCs**) also signaling to T-cells in the MHC-I network (**Fig. 1H**). Because this analysis was restricted to CD45 cells, and 9464D tumor cells express little MHC-I at baseline (**Fig. 2A; Extended Data Fig. 1**), these interactions reflect inferred antigen-MHC-I presentation by immune cells rather than by tumor cells. Network-centrality analysis showed redistribution of sender, receiver and influencer roles with treatment across antigen-presentation and inflammatory pathways, with DC subsets, pDCs and mo/macs prominent in several networks (**Fig. 1I; Extended Data Fig. 2E,K**). These changes were accompanied by expansion of ICAM- and TNF-associated communication networks (**Fig. 1J,K**), suggesting coordinated inflammatory crosstalk. Together, these findings suggest that aGD2+aCD40 extensively reshapes immune-cell communication networks within the TME, enhancing antigen-presentation-associated and inflammatory interactions.

**Figure 2.**
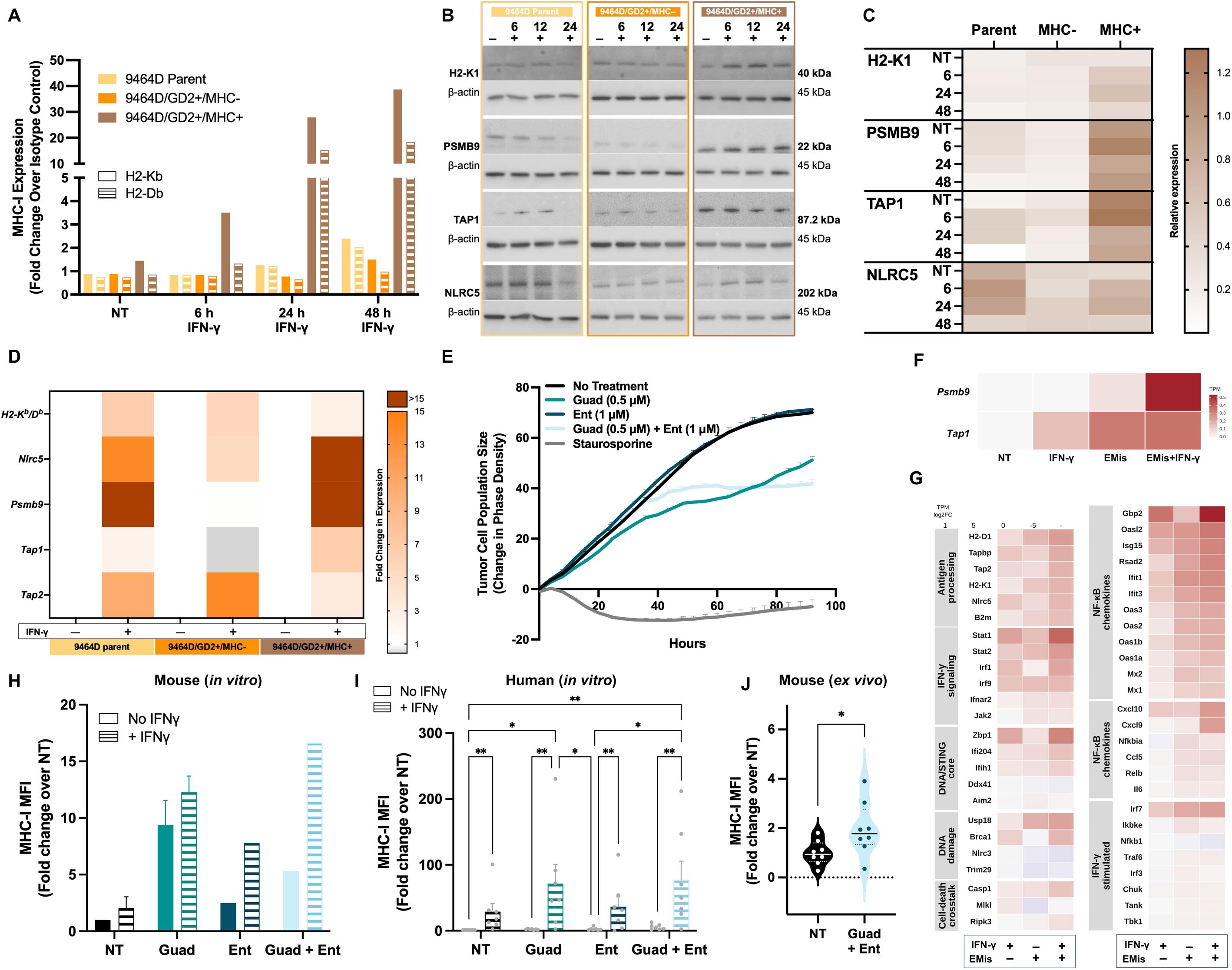
Epigenetic reprogramming restores antigen-processing machinery and MHC-I expression in NBL. **A)** Surface MHC-I expression (H2-K^b^ and H2-D^b^) on 9464D parent, 9464D/GD2^+^/MHC-I^−^, and 9464D/GD2^+^/MHC-I^+^ tumor variants following 6, 12 and 24 h of IFN-γ stimulation. **B-C)** Representative Western blots (**B**) and relative protein expression (normalized to β-actin) (**C**) of antigen-processing and presentation machinery components (H2-K^b^, TAP1, PSMB9, and NLRC5) following 6, 24 and 48 h after IFN-γ stimulation. **D**) Relative expression of MHC-I pathway genes following IFN-γ stimulation, demonstrating defective induction of *Tap1* and *Psmb9* in 9464D/GD2^+^/MHC-I^−^ cells compared with 9464D parent and 9464D/GD2^+^/MHC-I^+^ cells. **E**) Dose-dependent changes in phase density of 9464D/GD2 /MHC-I cells following treatment with guadecitabine and entinostat, alone or in combination, were assessed using IncuCyte S3. Guadecitabine (1 μM) and entinostat (2 μM) were selected for subsequent *in vitro* experiments. **F-G)** Bulk RNA-sequencing analysis of 9464D/GD2^+^/MHC-I^−^ cells, untreated or treated with guadecitabine + entinostat +/− IFN-γ, showing relative *Tap1* and *Psmb9* expression (**F**), and transcriptomic changes of IFN-γ-responsive gene programs (**G**). **H**) Surface MHC-I expression on 9464D/GD2^+^/MHC-I^−^ cells following treatment with guadecitabine, entinostat, or the combination *in vitro*. **I**) Surface MHC-I expression on five human NBL cell lines (each dot within a bar represents a separate line) following *in vitro* treatment with guadecitabine, entinostat, or the combination. **J)** Surface MHC-I expression on established 9464D/GD2+/MHC-I^−^ murine tumors on day 12 with EMis *in vivo*. Two independent studies combined, n=3-4 mice/group/study.

### Epigenetic reprogramming restores IFN-γ-responsive MHC-I antigen expression in HR-NBL

MHC-I expression differed markedly among the 9464D variants following *in vitro* treatment with IFN-γ, with minimal expression on the parental 9464D line and the 9464D/GD2^+^/MHC-I variant, whereas 9464D/GD2^+^/MHC-I^+^ cells showed robust MHC-I induction (**Fig. 2A; Extended Data Fig. 1**).^19^ We previously demonstrated that, following immunotherapy, 9464D/GD2 /MHC-I tumors upregulated surface MHC-I expression *in vivo,* whereas 9464D/GD2 /MHC-I tumors remained unable to express surface MHC-I.^19^ Consistent with this phenotype, IFN-γ failed to induce the antigen-processing machinery components TAP1 and PSMB9 in 9464D/GD2 /MHC-I cells, whereas both proteins were induced in 9464D/GD2 /MHC-I cells (**Fig. 2B,C**). Further analysis revealed that IFN-γ induced expression of the MHC-I pathway genes *H2-Kb*, *H2-Db*, *Nlrc5*, and *Tap2* across all three variants; however, neither *Tap1* nor *Psmb9* expression increased in 9464D/GD2 /MHC-I cells (**Fig. 2D**). Because *Tap1* and *Psmb9* share a bidirectional promoter, the coordinated failure to induce both genes suggested epigenetic repression of this single-promoter locus.

We investigated whether epigenetic reprogramming could restore MHC-I antigen-presentation machinery in HR-NBL. Dose titrations of guadecitabine, a DNMTi, and entinostat, a HDACi, identified concentrations that preserved viability of 9464D/GD2^+^/MHC-I^−^ variant cells, allowing for assessment of transcriptional reprogramming (**Fig. 2E; Extended Data Fig. 3A,B**). Given the complementary roles of DNA methylation and histone acetylation in regulating gene expression in cancer, we evaluated combined DNMT and HDAC inhibition.^21, 22, 23^ Combined DNMT and HDAC inhibition restored expression of the previously unresponsive *Tap1*/*Psmb9* locus in 9464D/GD2^+^/MHC-I cells, with further induction following IFN-γ stimulation (**Fig. 2F**). Transcriptomic analyses revealed broader changes in IFN-γ-responsive gene expression programs (**Fig. 2G; Extended Data Fig. 3C**). Consistent with restoration of *Tap1* and *Psmb9* expression, surface MHC-I expression was recovered in 9464D/GD2^+^/MHC-I cells, with combined guadecitabine, entinostat, and IFN-γ treatment producing the strongest response (**Fig. 2H**). The translational relevance of this strategy was supported in five human HR-NBL cell lines, where combined guadecitabine and entinostat treatment consistently induced the highest levels of surface MHC-I expression *in vitro* (**Fig. 2I**), and *in vivo* on established 9464D/GD2^+^/MHC-I^−^ tumors (**Fig. 2J**).

### EMis enhance anti-GD2/CD40 immunotherapy through CD8^+^ T-cell-dependent mechanisms

We next tested whether the combination of guadecitabine and entinostat (herein referred to as “EMis”) could enhance the efficacy of aGD2+aCD40 and promote adaptive immune responses in HR-NBL. Mice bearing 9464D/GD2 /MHC-I tumors were treated according to the schema shown in **Fig. 3A**, except that anti-CTLA-4 (aCTLA-4) was not included in the experiments shown in Fig. 3B-D. Since EMis increased programmed death-ligand 1 (PD-L1) expression (**Extended Data Fig. 4A,B**), PD-1 blockade was incorporated into subsequent studies using anti-PD-1 mAb (aPD-1). The greatest antitumor activity was observed with the combination of aGD2+aCD40+aPD-1+EMis (**Fig. 3B; Extended Data Fig. 4C**). Across multiple independent experiments, this combination treatment significantly delayed tumor growth and prolonged survival relative to untreated mice (**Fig. 3C,D**).

**Figure 3.**
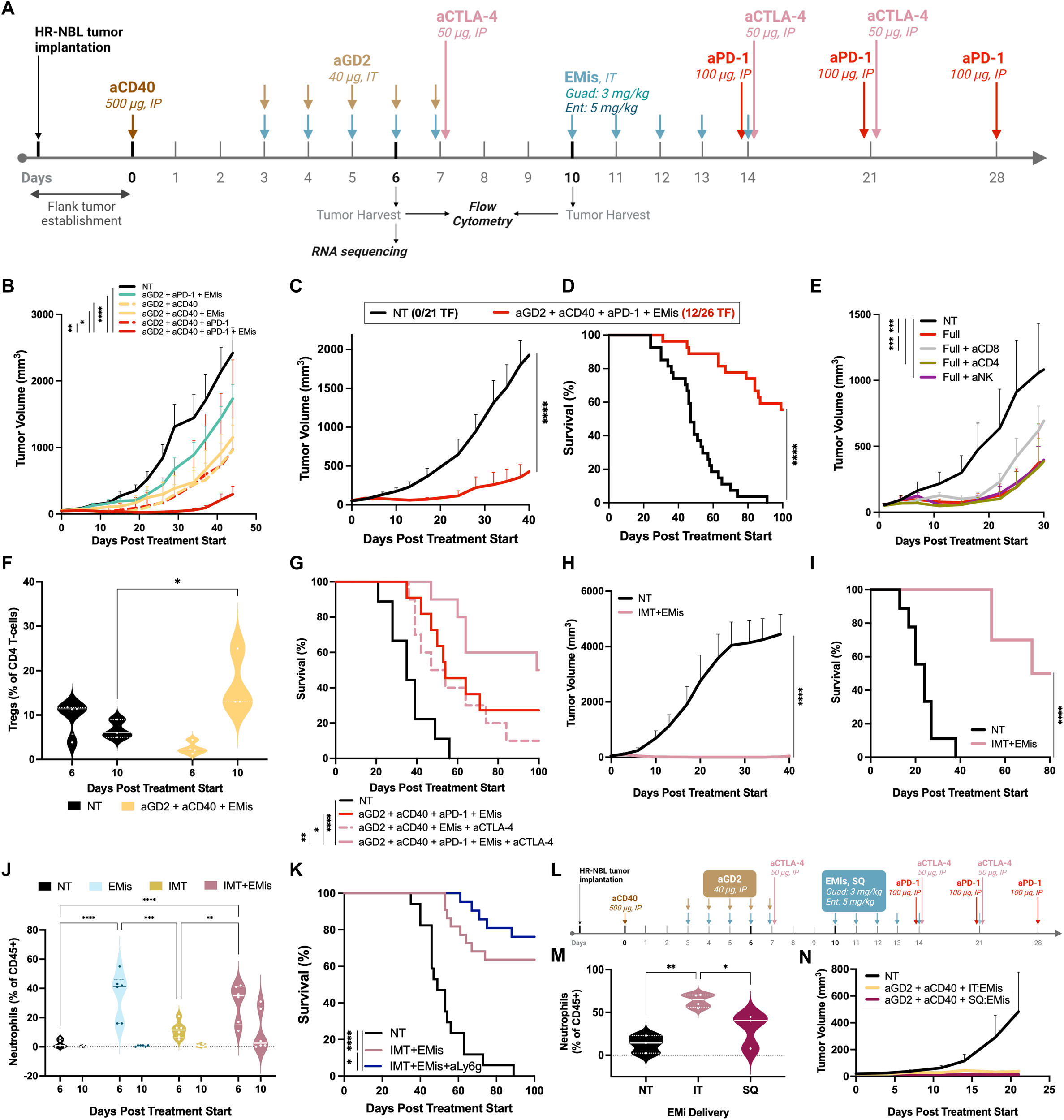
EMis enhance aGD2+aCD40 immunotherapy through CD8^+^ T-cell-dependent mechanisms. **A)** Treatment schema for mice bearing HR-NBL tumors treated with aGD2, aCD40, immune checkpoint blockade, and EMis. **B**) Tumor growth following treatment with the indicated regimens, demonstrating enhanced tumor control following combined aGD2+aCD40+aPD-1+EMis therapy. Three independent studies combined, n=5-7 mice/group. **C,D**) Pooled data from three independent experiments (n=5-7 mice/group/study) showed that the addition of EMis and aPD-1 significantly delayed tumor growth (**C**) and prolonged survival (**D**) compared with untreated mice. TF=tumor free. **E)** Tumor growth following treatment with aGD2+aCD40+aPD-1+EMis (T=treated) and depletion of CD8 T-cells, CD4 T-cells, or NK cells during therapy. Two independent studies combined, n=5-7 mice/group **F)** Frequency of intratumoral Tregs (CD4^+^CD25^+^Foxp3^+^ as a percentage of CD4 T-cells) 10 days after treatment initiation was increased with aGD2+aCD40+aPD-1+EMis treatment. **G**) Addition of aCTLA-4 further enhanced antitumor efficacy when combined with aPD-1-containing therapy. aGD2+aCD40+aPD-1+aCTLA-4 herein referred to as “IMT”. Two independent studies combined, n=5-7 mice/group **H-I**). SVJae mice bearing TAM6 tumors showed significantly delayed tumor growth (**H**) and improved survival (**I**) with aGD2+aCD40+aPD-1+aCTLA-4+EMis (IMT+EMis) vs. untreated mice. Two independent studies combined, n=5-7 mice/group/study. **J**) 9464D/GD2 /MHC-I intratumoral neutrophil frequency (CD11b^+^/Ly6G^+^/Ly6c^+^, as a percentage of CD45 cells) at days 6 and 10 increased following IT treatment with EMis**. K**) Neutrophil depletion with anti-Ly6G significantly enhanced therapeutic efficacy of IMT+EMis. Three independent studies combined, n=5-7 mice/group/study. **L-N)** Experimental schema (**L**). C57BL/6 mice bearing flank 9464D/GD2 /MHC-I tumors received IP-administered aGD2, aCD40, aPD1, and aCTLA4 together with either subcutaneous (SQ) EMis or intratumoral (IT) EMis and IT aGD2 (in place of IP aGD2) **(L).** SQ-EMis reduced neutrophil infiltration relative to IT-EMis+aGD2 **(M)**. SQ-EMis elicited antitumor efficacy comparable to that achieved with IT-EMis+aGD2 **(N)**. Representative data of two independent studies, n=7-8 mice/group/study.

Depletion studies were performed to determine which immune populations contributed to therapeutic efficacy of the aGD2+aCD40+aPD-1+EMis regimen (labeled “T” for treated). CD8 T-cell depletion significantly inhibited therapeutic benefit, whereas depletion of CD4 T-cells or NK cells had no significant effect (**Fig. 3E**), indicating a critical role for CD8 T-cells in mediating the antitumor response. Flow cytometric analysis revealed increased regulatory T-cell (Treg) frequency within the TME 10 days after treatment initiation (**Fig. 3F**), suggesting a potential compensatory immunosuppressive response and prompting CTLA-4 blockade. The addition of aCTLA-4 further improved antitumor efficacy when combined with aPD-1 (**Fig. 3G**). Testing of this regimen in a separate HR-NBL model, TAM6, syngeneic to SVJae mice^29^, further confirmed that addition of EMis to immunotherapy (aGD2+aCD40+aPD-1+aCTLA-4, here referred to as “IMT”) improved antitumor efficacy **(Fig. 3H,I).**

Because guadecitabine administration has been reported to induce local inflammatory responses, including neutrophil recruitment^24^, we next examined the contribution of neutrophils to treatment outcome during intratumoral (IT) administration of EMis. The role of neutrophils in NBL remains incompletely defined. Although neutrophil-lineage cells with immunosuppressive polymorphonuclear myeloid-derived suppressor cell (PMN-MDSC) features have been identified in NBL tumors, neutrophils can also mediate antitumor activity depending on the therapeutic context.^17, 25, 26, 27^ Treatment with IMT+EMis significantly increased intratumoral neutrophil infiltration, as did EMis alone (**Fig. 3J)**. The increased neutrophil infiltration associated with EMis was detrimental to therapeutic efficacy as neutrophil depletion during treatment significantly improved response (**Fig. 3K**).

With the goal of minimizing this neutrophil accumulation without compromising antitumor activity, we investigated whether the delivery method of the EMis influenced neutrophil recruitment. Changing from IT injection to subcutaneous (SQ) EMis given at a site distal to the tumor (abdomen) (**Fig. 3L**) significantly reduced neutrophil infiltration relative to IT delivery of EMis (**Fig. 3M**) while retaining antitumor efficacy when combined with IMT (**Fig. 3N**). Because IT administration of EMis increased neutrophil infiltration and may be less clinically translatable due to limited accessibility of some tumor sites,^28^ SQ administration was adopted for subsequent studies, facilitating evaluation of EMi-mediated changes in the TME independent of delivery-associated inflammation.

### SQ delivery of EMis retains efficacy in translationally relevant orthotopic HR-NBL models

To evaluate the translational potential of this regimen, orthotopic HR-NBL models were established by implanting tumors into the adrenal glands of syngeneic mice and treated using the same SQ-EMis+IMT regimen (**Fig. 4A**). When 9464D/GD2^+^/MHC-I^−^ adrenal tumor establishment was detected by ultrasound (day 20 post-implantation), treatment with EMis+IMT was started. In this case, EMis+IMT significantly prolonged survival relative to untreated controls, although all mice ultimately succumbed to disease (**Fig. 4B,C**). To enable detection of earlier tumor implantation before tumors became measurable by ultrasound, we used 9464D/GD2^+^/MHC-I^−^/Luc cells expressing luciferase (**Extended Data Fig. 4D-F**). Treatment initiated on day 1 or day 8 after adrenal implantation resulted in durable tumor control, with several mice remaining tumor-free through day 100 (**Fig. 4D-F**). Similarly, in the more rapidly growing TAM6 orthotopic model, IMT+EMis induced significant tumor control and increased survival (**Fig. 4G-I**).

**Figure 4.**
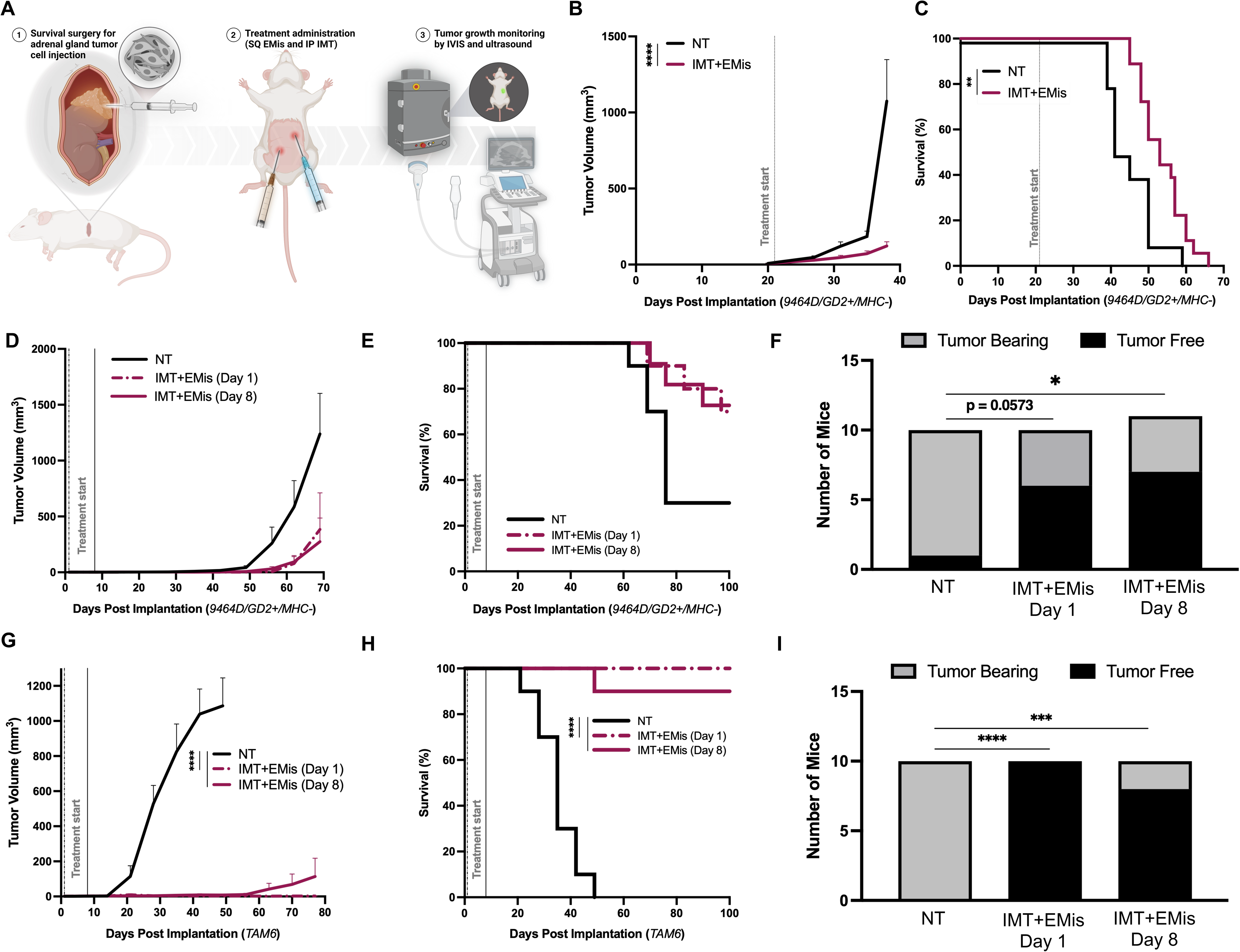
SQ delivery of EMis retains antitumor activity in flank and orthotopic NBL models. **A)** Schematic of orthotopic intra-adrenal tumor implantation and treatment with SQ-EMis and IP-administered IMT (aGD2+aCD40+aPD-1+aCTLA-4). **B,C)** Tumor progression (**B**) and survival (**C**) of orthotopic 9464D/GD2 /MHC-I tumors treated beginning on day 20 after implantation. Two independent studies combined, n=5-7 mice/group/study. **D-F)** Tumor growth (**D**), survival (**E**), and response (**F**) of orthotopically implanted 9464D/GD2 /MHC-I tumors with treatment beginning on day 1 or day 8 after implantation. Two independent studies combined, n=5-7 mice/group/study. **G-I)** Tumor growth (**G**), survival (**H**), and response (**I**) of orthotopically implanted TAM6 tumors with treatment beginning on day 1 or day 8 after implantation. Two independent studies combined, n=5-7 mice/group/study.

### EMi-containing therapy alters tumor-cell state transitions and fibroblast composition

To define the impact of EMis on the TME, we performed scRNA-seq on 9464D/GD2^+^/MHC-I^−^ flank tumors harvested six days after treatment initiation across five arms: untreated, aCD40 alone, aGD2+aCD40, EMis, and aGD2+aCD40+EMis (**Fig. 5 and Extended Data Fig. 5-7**). Immunotherapy-treated groups received only the aGD2 and aCD40 components of the immunotherapy regimen, since they were harvested on day 6 before aPD-1 and aCTLA-4 were administered (**Fig. 3A**). Canonical lineage markers were used to assign major cell types (*Hand2*, tumor—in addition with copyKAT analysis; *Ptprc*, immune; *Col3a1*, fibroblast; *Pecam1*, endothelial), and the malignant, immune, and stromal compartments were subsequently re-clustered independently (**Extended Data Fig. 5A-C**). Malignant identity was confirmed by inferred copy-number analysis, which identified several of the *Hand2*-high clusters as aneuploid relative to diploid immune and stromal reference cells (**Extended Data Fig. 7A-C**). Treatment induced coordinated transcriptional changes across immune, tumor, and stromal compartments (**Extended Data Fig. 5-7**).

**Figure 5.**
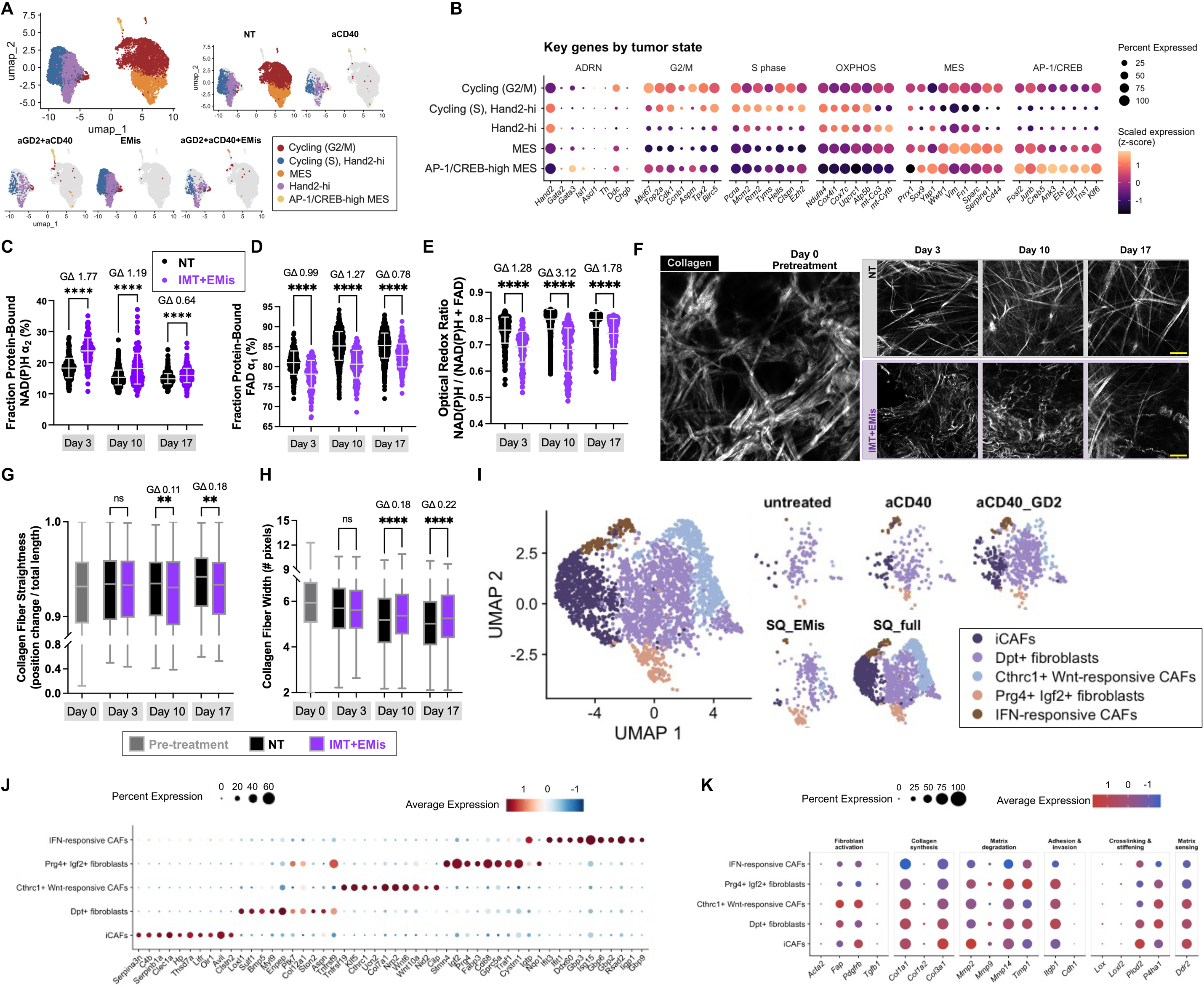
Immunotherapy with EMis remodels tumor-cell states and stromal fibroblast populations. **A,B)** scRNA-seq analysis of 9464D/GD2 /MHC-I tumors. UMAP visualization of tumor-cell states shown in aggregate and split by treatment group (**A**) and expression of the gene signatures used to define each state (**B**) revealing a decrease in proliferative and mesenchymal tumor-cell states and enrichment of intermediate metabolic states following treatment. **C,D)** *Ex vivo* live-tumor optical metabolic imaging of single 9464D/GD2 /MHC-I tumor cells at days 3, 10, and 17 of therapy showing the fraction of protein-bound NAD(P)H (α ; **C**) and the fraction of protein-bound FAD (α ; **D**). **E)** Optical redox ratio [NAD(P)H/(NAD(P)H + FAD) fluorescence intensity] of single tumor cells over time, with the largest treatment-associated change observed on day 10. Effect sizes are shown above each comparison as GΔ (Glass’s delta; large effect defined as GΔ ≥ 0.75); ****P < 0.0001, ns = not significant. **F-H)** Representative second harmonic generation images of collagen within ex vivo live 9464D/GD2 /MHC-I tumors (**F**) and quantification of collagen fiber straightness (**G**) and width (**H**) at day 0 (pretreatment) and days 3, 10, and 17 of therapy, demonstrating reduced fiber straightness following treatment. Scale bar = 50 μm. Single independent study, n=2-3 mice/imaging day. **I,J)** UMAP visualization of fibroblast subsets shown in aggregate and split by treatment group (**I**) and expression of the gene signatures defining each fibroblast population (**J**). Cthrc1 Wnt-responsive and IFN-responsive CAF states were enriched following treatment. **K)** Gene-set scoring of fibroblast populations across programs associated with fibroblast activation, collagen synthesis, matrix degradation, adhesion and invasion, crosslinking and stiffening, and matrix sensing.

Within the tumor compartment, malignant cells clustered into five states defined by adrenergic (ADRN), cell-cycle, oxidative phosphorylation (OXPHOS) and mesenchymal (MES) gene programs: i) ADRN-proliferating, ii) cycling intermediate-OXPHOS, iii) intermediate-OXPHOS, iv) MES, and v) AP-1/CREB-high MES (**Fig 5B; Extended Data Fig. 7D,E**). Single-cell analysis revealed treatment-associated shifts in the composition of tumor-cell states, reducing ADRN-proliferating and MES-associated populations while enriching intermediate-OXPHOS states (**Fig. 5A; Extended Data Fig. 7E**). We therefore asked whether the inferred shift toward intermediate-OXPHOS states corresponded to a measurable change in tumor cell metabolism *in vivo*.

To determine whether these therapy-induced transcriptional changes were accompanied by functional metabolic remodeling, we performed optical metabolic imaging of live NBL tumors (**Fig. 5C-E**). Consistent with the emergence of intermediate tumor cell states identified by scRNA-seq, treatment induced dynamic metabolic changes over time. Significant shifts in NAD(P)H fluorescence lifetime parameters were detected as early as day 3 following treatment initiation, including an increase in the protein-bound NAD(P)H fraction, consistent with altered metabolic activity and reduced reliance on glycolysis-associated metabolism (**Fig. 5C**). The protein-bound FAD fraction was likewise reduced at every time point examined, with the largest effect on day 10, suggesting broader changes in mitochondrial metabolic activity (**Fig. 5D**). These alterations were accompanied by progressive shifts in cellular redox state, with treated tumors exhibiting a lower optical redox ratio by day 10, indicative of a more oxidized metabolic state (**Fig. 5E**). Together, these imaging data provide functional evidence of treatment-associated metabolic alterations that complement the tumor-cell state changes identified by scRNA-seq, consistent with a shift in cellular metabolic activity toward a more oxidized phenotype.

Ex vivo live tumor imaging revealed marked alterations in collagen architecture following treatment with aGD2+aCD40+EMis (**Fig. 5F**), including reduced collagen fiber straightness and increased fiber width at both days 10 and 17 after treatment initiation (**Fig. 5G,H**). Along this line, fibroblasts represented a substantial fraction of the non-tumor compartment identified by scRNA-seq, and underwent extensive transcriptional changes following treatment. Five fibroblast states were resolved by clustering: i) inflammatory cancer-associated fibroblasts (iCAFs), ii) *Dpt* fibroblasts, iii) *Cthrc1* Wnt-responsive CAFs, iv) *Prg4 Igf2* fibroblasts, and v) IFN-responsive CAFs. The relative representation of fibroblasts in the *Cthrc1* Wnt-responsive and IFN-responsive states was higher following aGD2+aCD40 treatment and these relative proportions were further increased by the addition of EMis (**Fig. 5I,J**). These shifts were accompanied by enrichment of transcriptional programs associated with fibroblast activation and extracellular matrix remodeling, including collagen production, matrix organization, mechanosensing, and tissue restructuring (**Fig. 5K**).

### EMi-containing therapy reprograms myeloid populations and promotes macrophage activation

Therapy also altered the composition and activation states of HR-NBL immune-cell populations. Clustering resulted in 9 major immune-cell populations including macrophages, mature regulatory DCs (mregDCs), pDCs, neutrophils, NK cells, B cells, plasma cells, and conventional and cycling T-cells. The composition of these tumor-infiltrating leukocyte populations was altered with immunotherapy, which was intensified by the addition of EMis (**Fig. 6A,B**). Six NK cell subpopulations were distinguished by expression of tissue-residency, maturation, IFN response, cytotoxicity, and exhaustion programs and were classified as resting, immature *Tcf7*, activated mature, proliferating, non-cytotoxic *Gzm*-high, and *Cxcr6 Rora* ILC1-like cells. Expansion of the activated mature and proliferating NK subsets was most prominent in treatment groups containing aCD40 (**Fig. 6C,D**). By flow cytometry, CD107a expression in NK cells was significantly increased 24 days after treatment initiation, whereas granzyme B/perforin (GB/Prf) expression was not significantly altered (**Fig. 6E,F**), indicating enhanced NK-cell degranulation. CD4 T-cells clustered into 10 subpopulations: naïve-like cells, IFN-responsive naïve-like cells, activated CD4 T-cells, Th1-like effectors, *Plzf* innate-like cells, γδ T-cells, and four regulatory subsets (Tregs, *Ccr8*-high Tregs, *Gzmb* effector Tregs and *Lrig1*-high Tregs).

**Figure 6.**
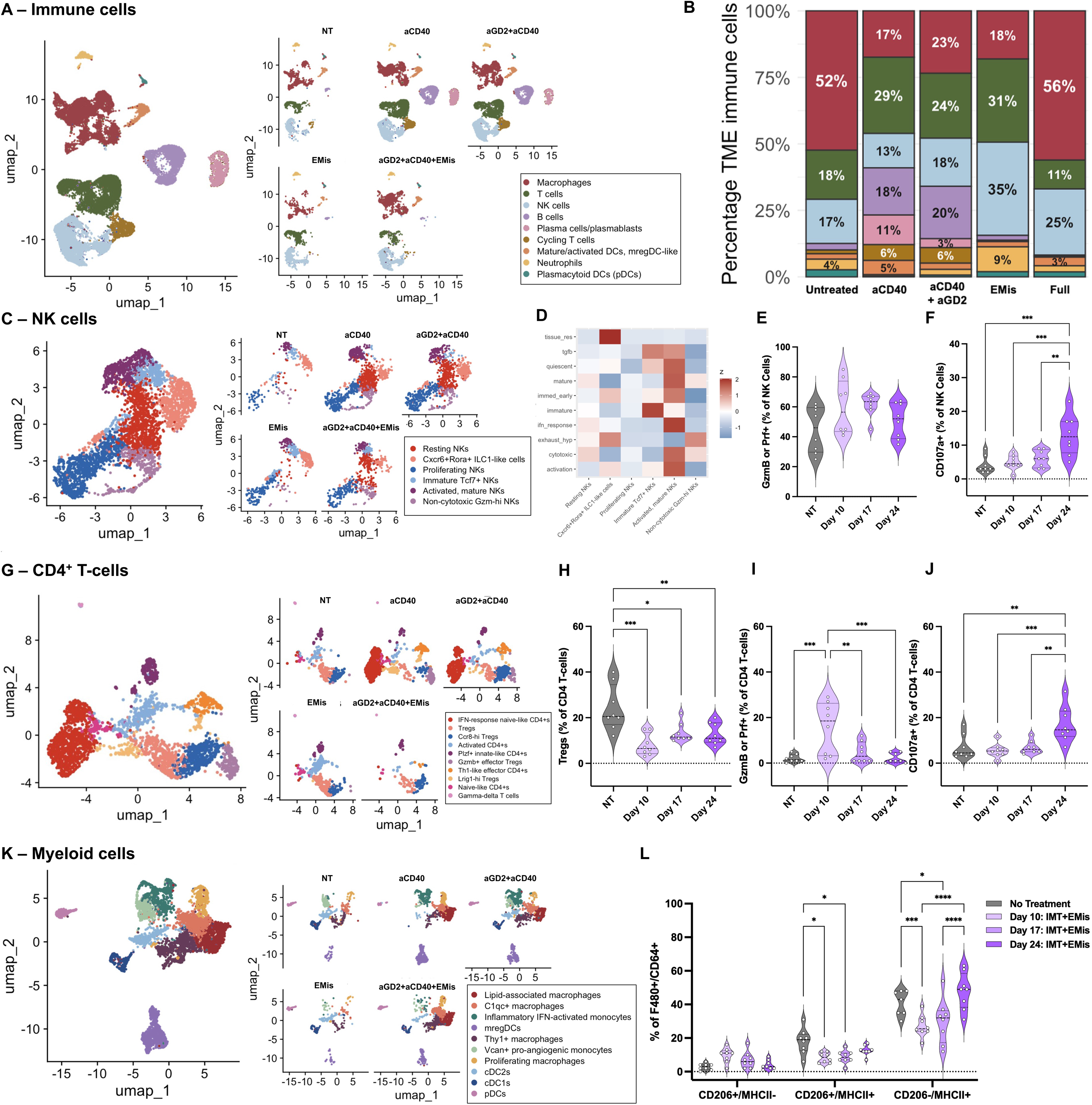
Immunotherapy with EMis reshapes immune-cell populations and macrophage states. **A)** scRNA-seq analysis of 9464D/GD2^+^/MHC tumors. UMAP visualization of tumor-infiltrating immune populations six days after treatment initiation, shown in aggregate and split by treatment arm, with cell-type annotation based on canonical marker expression. (**B**) Relative abundance of each immune population across treatment groups. **C,D)** NK-cell subsets identified by scRNA-seq, shown as UMAPs split by treatment arm (**C**) and as mean program scores per NK cluster (**D**), revealing expansion of activated mature and proliferating NK populations in aCD40-containing treatment groups. **E,F)** Longitudinal flow-cytometric analysis of granzyme B/perforin (GB/Prf) (**E**) and CD107a (**F**) expression by intratumoral NK cells. Treatment with IMT (aGD2+aCD40+aPD-1+aCTLA-4) was associated with increased NK-cell degranulation, with the highest CD107a expression observed on day 24. **G)** CD4 T-cell subsets identified by scRNA-seq six days after treatment initiation, shown as UMAPs split by treatment arm. **H-J)** Longitudinal flow cytometric analysis of CD4 T-cells showing reduced frequencies of intratumoral Tregs following treatment with IMT+EMis relative to untreated controls (**H**), increased GB/Prf expression at day 10 (**I**), and increased CD107a expression by day 24 (**J**). **K)** Myeloid populations identified by scRNA-seq, shown as UMAPs split by treatment arm. **L)** Flow cytometric analysis of F4/80 CD64 macrophage subsets. Two independent studies combined, n=4 mice/group/study. \**P* < 0.05, \*\**P* < 0.01, \*\*\**P* < 0.001, \*\*\*\**P* < 0.0001.

Samples from aCD40-containing treatment groups exhibited increased representation of IFN-responsive naïve-like CD4^+^ T-cells and *Gzmb*^+^ effector Tregs within the CD4^+^ T-cell compartment. Addition of EMis markedly reduced the representation of IFN-responsive naïve-like CD4+ T-cells within the CD4+ T-cell compartment at this early timepoint (**Fig. 6G**). Longitudinal analyses further demonstrated dynamic remodeling of the intratumoral CD4^+^ T-cell compartment following treatment with aGD2+aCD40+EMis, including reduced Treg frequencies by day 10 relative to untreated controls (**Fig. 6H**), transiently increased GB/Prf expression at day 10 (**Fig. 6I**) and increased CD107a expression by day 24 (**Fig. 6J**). Ten myeloid cell populations were identified, including lipid-associated, *C1qc*, *Thy1* and proliferating macrophages; inflammatory IFN-activated and *Vcan* pro-angiogenic monocytes; and cDC1s, cDC2s, mregDCs, and pDCs (**Fig. 6K**). Both aGD2+aCD40 immunotherapy and EMis altered the composition of the infiltrating myeloid populations (**Fig. 6K; Extended Data Fig. 6)**. Tumors from EMi-containing treatment groups were enriched for lipid-associated and *C1qc* macrophages and relatively depleted of mregDCs. Consistent with this compositional shift, gene-set enrichment analysis (GSEA) identified enrichment of phagocytosis, phagosome maturation, and macrophage-activation programs alongside suppression of macrophage-migration pathways in EMi-treated tumors (**Extended Data Fig. 6B,E,F**). Longitudinal flow cytometric analyses demonstrated dynamic changes within F4/80 CD64 macrophages, with reduced frequencies of CD206 MHC-II cells at days 10 and 17 that returned to baseline levels by day 24 (**Fig. 6L**). As the scRNA-seq analysis resolved transcriptional states at a single day 6 timepoint whereas flow cytometry tracked marker-defined macrophage subsets longitudinally through day 24, these approaches provide complementary rather than directly comparable measures of macrophage remodeling.

### Therapy-induced metabolic reprogramming precedes delayed CD8^+^ T-cell activation

CD8 T-cell subpopulations identified by scRNA-seq included naïve-like, ISG, central memory-like, *Slamf6* progenitor-like, *Gzmk* effector-memory, exhausted, and proliferating states (**Fig. 7A-C**). Untreated tumors were dominated by exhausted CD8 T-cells (82% of the CD8 compartment), whereas aCD40-containing treatment markedly diversified this compartment, expanding naïve-like (40%), central memory-like (18%) and proliferating (18%) subsets. Notably, the addition of EMis was associated with delayed diversification of the CD8 T-cell compartment at day 6, with exhausted CD8 T-cells remaining predominant in tumors treated with EMis alone (86%) or aGD2+aCD40+EMis (76%) (**Fig. 7B**). Thus, aCD40 alone induced an early shift in the composition of the CD8 T-cell compartment away from the exhausted-dominant profile of untreated tumors, whereas inclusion of EMis delayed this response, resulting in CD8 T-cell frequencies and states at day 6 that resembled those of untreated tumors (**Fig. 7A,B**). Consistent with a quiescent, non-expanding T-cell compartment at this timepoint, module scoring predicted that glycolytic, TCA-cycle and OXPHOS programs were elevated almost exclusively within the proliferating CD8 T-cell subset, which was depleted in EMi-containing arms (**Extended Data Fig. 5E**).

**Figure 7.**
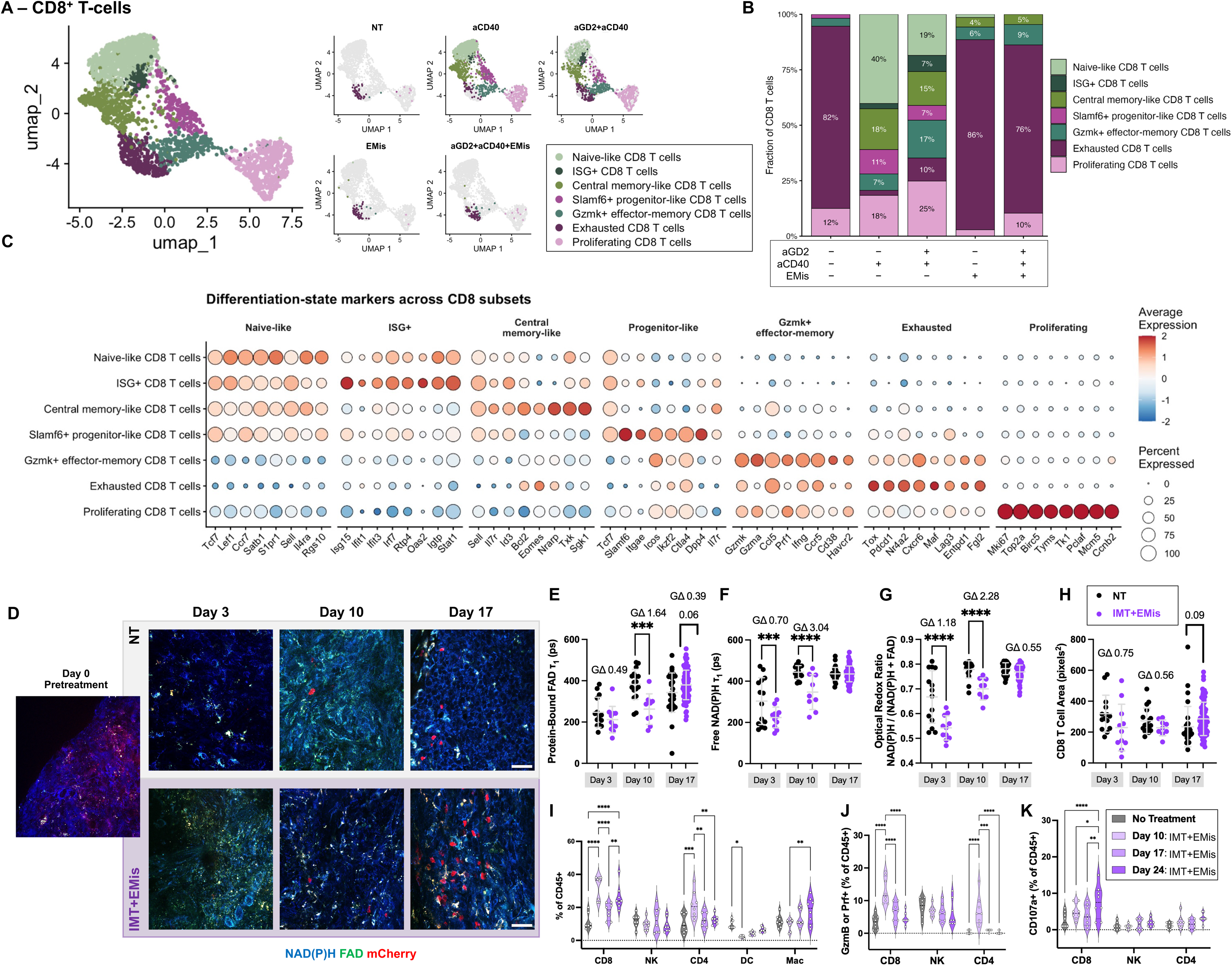
Metabolic reprogramming precedes the appearance of cytotoxic CD8^+^ T-cells. **A)** UMAP of CD8 T-cell subsets identified by scRNA-seq six days after treatment initiation, shown in aggregates and split by treatment group**. B)** Relative abundance of intratumoral CD8 T-cell subsets, showing predominance of exhausted CD8 T cells in untreated tumors and tumors receiving EMis alone, and increased subset diversity following aCD40-containing treatment in the absence of EMis. **C**) Dot plot of the differentiation-state marker genes used to annotate each CD8^+^ T-cell subset. **D**) Representative *ex vivo* live-tumor images showing progressive accumulation of mCherry CD8 T-cells, with peak infiltration observed on day 17. NAD(P)H (blue) and FAD (green) autofluorescence are shown. Single independent study, n=2-3 mice/imaging day. **E,F)** Optical metabolic imaging of intratumoral CD8 T-cells revealed shifts in protein-bound FAD lifetime (τ ; **E**) and free NAD(P)H lifetime (τ ; **F**) over the course of therapy (IMT=aGD2+aCD40+aPD-1+aCTLA-4), consistent with dynamic shifts in CD8 T-cell metabolic state. **G)** Optical redox ratio of intratumoral CD8 T-cells measured throughout treatment. **H)** Quantification of total intratumoral CD8 T-cell area by ex vivo live-tumor imaging over the course of therapy, demonstrating a trend toward increased CD8 T-cell infiltration by day 17 in IMT+EMis-treated mice compared with untreated controls. **I)** Flow cytometric quantification of intratumoral immune-cell populations showing changes in CD8 T-cells, NK cells, CD4 T-cells, dendritic cells, and macrophages following treatment with IMT+EMis. **J,K)** Flow cytometric analysis of cytotoxic lymphocyte populations. GB/Prf expression increased both in CD8 T-cells and CD4 T-cells at day 10 following treatment and returned toward baseline at days 17 and 24. Two independent studies combined, n=4 mice/group/study (**J**). CD107a expression was highest on CD8 T-cells among all tumor-infiltrating lymphocyte populations (**K**). \**P* < 0.05, \*\**P* < 0.01, \*\*\**P* < 0.001, \*\*\*\**P* < 0.0001.

Unsurprisingly, few CD8^+^ T-cells were identified in treated tumors by *ex vivo* live-tumor metabolic imaging on day 3 (**Fig. 7D**). Specifically, day 10 was characterized by a transient shift in CD8 T-cell metabolism, including reduced protein-bound FAD lifetime (τ1) and free NAD(P)H lifetime (τ1) (**Fig. 7E-F**). Following treatment completion, CD8 T-cells adopted a distinct metabolic profile characterized by a trend toward increased protein-bound FAD lifetime at day 17 (**Fig. 7E**; P = 0.06), whereas NAD(P)H levels remained unchanged (**Fig. 7F**). Similarly, the optical redox ratio was significantly reduced during therapy (days 3 and 10) and returned to baseline by day 17 (**Fig. 7G**). Together, these findings indicate that CD8 T-cells undergo dynamic metabolic changes during treatment administration, followed by recovery after treatment cessation, which may contribute to response.

Although CD8 T-cell area was unchanged at days 3 and 10, a trend toward increased total intratumoral CD8 T-cell area was observed at day 17 (**Fig. 7H**). Ex vivo live-tumor imaging confirmed this delayed response, demonstrating an intratumoral influx of mCherry CD8 T-cells over time following aGD2+aCD40+EMis, with peak infiltration observed at day 17 (**Fig. 7D**). Flow cytometric analyses further demonstrated dynamic changes in intratumoral CD8 T-cell frequencies during therapy (**Fig. 7I**), coupled with increased GB/Prf expression in both CD4 and CD8 T-cells at day 10 and increased frequencies of CD107a-expressing CD8 T-cells by day 24 (**Fig. 7J,K**). While both CD4 T-cells and NK cells likely contribute to the observed antitumor immunity, as reflected by increased CD107a expression in those populations (**Fig. 6F,J**), their contribution with respect to all CD45^+^ cells appears minimal (**Fig. 7K**), consistent with data showing that depletion of either population did not affect disease outcome (**Fig. 3E**). In contrast, CD8 T-cells exhibited the highest CD107a expression among tumor-infiltrating lymphocyte populations (**Fig. 7K**), and CD8 T-cell depletion significantly reduced tumor control (**Fig. 3E**), suggesting CD8 T-cells are the dominant cytotoxic effector population within the TME.

## DISCUSSION

HR-NBL remains difficult to cure because tumors employ multiple mechanisms of treatment resistance, including immune escape by defective antigen presentation and abundant immunosuppressive myeloid populations creating a restrictive TME with limited T-cell infiltration. Here, we first demonstrate that CD40 agonism augments the antitumor effect of aGD2, with the combination treatment altering the immune cell composition and increasing immune crosstalk in the TME. EMis further restore or enhance immunogenicity in both human (*in vitro*) and murine (*in vitro* and *in vivo*) HR-NBL models including MHC-I expression through the associated antigen-processing machinery (*Tap1*, *Psmb9*) and broader IFN-γ responsive transcriptional programs. Restoration of tumor MHC-I expression and associated programs offers one plausible mechanism by which EMis could enhance susceptibility to T-cell-mediated immune responses. We note, however, that although we demonstrate both EMi-mediated restoration of MHC-I and a requirement for CD8 T-cells in the therapeutic response, these observations were established in separate experiments, and the present data do not demonstrate that restored tumor MHC-I directly mediates CD8 T-cell recognition or antitumor activity. In murine HR-NBL tumor models, EMis enhanced the efficacy of aGD2+aCD40-based immunotherapy through mechanisms extending beyond restoration of tumor immunogenicity, including coordinated changes in stromal composition, immune-cell states, extracellular matrix organization, and cellular metabolism. Notably, therapeutic benefit was associated with a temporal sequence in which early microenvironmental remodeling preceded the delayed emergence of cytotoxic CD8 T-cell responses required for durable tumor control.

An important finding of this study was that CD40 agonism substantially enhanced the antitumor activity of aGD2 and remodeled predicted immune communication networks within the HR-NBL TME. CD40 activation expanded pathways associated with antigen presentation and inflammatory signaling while identifying myeloid populations as central coordinators of these responses. These observations are consistent with the established role of CD40 agonism in promoting activation of antigen-presenting cells and support the use of CD40-targeted approaches as a foundation upon which additional strategies, including epigenetic reprogramming, can build.

A major objective of this study was to determine whether epigenetic reprogramming could reverse mechanisms that limit responsiveness to immunotherapy in HR-NBL, particularly defective antigen presentation. Consistent with prior reports of epigenetic repression of antigen presentation pathways in NBL,^29, 30, 31^ we found that guadecitabine and entinostat restored and/or enhanced surface MHC-I expression across murine and human HR-NBL models. Beyond aGD2+aCD40-based immunotherapy, restoration of tumor cell MHC-I expression may also improve responsiveness to emerging immunotherapeutic strategies under investigation for HR-NBL that rely on MHC-mediated antigen presentation, including peptide-centric T-cell therapies and mRNA vaccine approaches.^32, 33^ However, several observations suggest that increased tumor immunogenicity via MHC-I expression alone does not fully account for the therapeutic effects we observed in our mouse models. Antitumor response trends varied between NBL cell lines (9464D/GD2 /MHC-I, TAM6) and tumor locations (flank, orthotopic). Separately, the breadth of transcriptional, stromal, and immune changes within the TME of the 9464D/GD2 /MHC-I flank tumor model pointed to additional mechanisms beyond restoration of antigen presentation. Notably, in the orthotopic 9464D model, therapeutic benefit was substantially greater when treatment was initiated before tumors became detectable by ultrasound than when treatment was initiated after establishment of measurable disease. Although these studies do not formally model minimal residual disease, they suggest that this therapeutic strategy may be particularly effective in low-tumor-burden settings, where immune-mediated tumor control may be more readily achieved. Given that anti-GD2-based immunotherapy is already used following consolidation therapy in HR-NBL, evaluation of EMi-containing regimens in residual-disease models warrants further investigation.

Single-cell analyses revealed marked shifts in tumor cell states, with loss of proliferative and mesenchymal-associated populations and enrichment of intermediate metabolic states following treatment. Prior studies have shown that epigenetic and metabolic programs are closely intertwined and can influence both tumor cell plasticity and antitumor immune responses, supporting broader effects of EMis on tumor biology and immune responsiveness.^34, 35, 36^ Consistent with these observations, metabolic alterations were detected across both malignant and immune compartments following treatment. Within the tumor compartment, single-cell analyses identified a shift toward intermediate metabolic states, while longitudinal optical metabolic imaging demonstrated early alterations in NAD(P)H and FAD fluorescence lifetimes together with changes in tumor cell redox state. Parallel metabolic changes were observed in CD8 T-cells, where dynamic alterations in NAD(P)H, FAD, and redox measurements occurred during treatment and preceded the acquisition of cytotoxic effector characteristics. Importantly, these metabolic changes were detected before the observed preponderance of cytotoxic CD8 T-cells within the TME. Similar temporal relationships have been observed in other settings where metabolic changes precede productive antitumor immunity.^37, 38^ Although the precise metabolic pathways responsible for these observations remain to be defined, coordinated changes across tumor, stromal, and immune compartments indicate broad effects of immunotherapy with EMis on the TME. Importantly, the cell-cell communication, pathway-enrichment, and trajectory analyses reported here are computational predictions and are hypothesis-generating. The specific signaling axes highlighted here, enriched programs, and state transition suggestions will require targeted perturbation and protein-level validation before the proposed mechanisms can be considered established. Relatedly, because EMi-mediated restoration of MHC-I was IFN-γ-dependent *in vitro,* the cellular source of intratumoral IFN-γ, its spatial distribution, and whether it is sufficient to drive MHC-I expression at the tumor-cell surface *in vivo* remain open questions that the present dataset was not designed to address.

Beyond tumor cells, combination therapy incorporating aCD40 with EMis reshaped the stromal compartment. Activated fibroblast populations expanded, programs associated with extracellular matrix organization were induced, and collagen fibers became less straight following treatment. Matrix architecture, including collagen fiber straightness and width, is increasingly recognized as an important determinant of immune-cell trafficking, immune exclusion, and responsiveness to immunotherapy.^39, 40, 41,42^ Because cancer-associated fibroblasts contribute to the establishment of immune-resistant microenvironments in NBL,^40^ these findings raise the possibility that EMis with immunotherapy support antitumor immunity not only by increasing tumor susceptibility to immune-mediated elimination but also by reshaping physical and signaling barriers within the TME. However, the functional consequences of these collagen architectural changes remain to be defined. Reduced collagen fiber straightness alone does not necessarily indicate improved immune-cell penetration, particularly in the context of concurrent fibroblast activation. Future studies examining collagen abundance, fiber organization, and the spatial relationship between collagen fibers and infiltrating CD8 T-cells will be important for determining whether ECM remodeling facilitates T-cell access to tumor cells or primarily reflects broader treatment-induced stromal reorganization.

Myeloid populations were similarly reshaped by treatment. Although CD40 agonism can activate neutrophils, the role of these cells within the TME appears to be context dependent.^12, 43, 44^ Consistent with prior studies demonstrating that neutrophils can limit responses to immunotherapy in NBL, neutrophil depletion enhanced the efficacy of immunotherapy with EMis, highlighting neutrophils as a potential barrier to therapeutic efficacy and providing a rationale for subcutaneous administration of EMis, which reduced neutrophil infiltration within the TME.^12, 43^ In addition, EMi-containing therapy altered macrophage composition, enriched populations associated with phagocytosis, and shifted the relative frequencies of marker-defined macrophage subsets over the course of therapy. The coordinated shift in neutrophil and macrophage populations further supports the conclusion that combination therapy remodels the TME toward a more immune-permissive state.

The therapeutic activity observed here was achieved using a multi-agent regimen that combines anti-GD2, CD40 agonism, checkpoint blockade, and epigenetic therapy. While these agents target complementary mechanisms of immune resistance, the safety, tolerability, and optimal scheduling of such combinations will require careful evaluation for clinical translation. Future studies will be needed to determine whether comparable efficacy can be achieved with simplified regimens or alternative dosing strategies that preserve therapeutic benefit while minimizing treatment-related toxicity.

Integration of single-cell transcriptomic, imaging, metabolic, and flow-cytometric analyses revealed a temporal sequence of changes across tumor, stromal, and immune compartments that would not have been apparent from a single endpoint analysis. Taken together, our findings support a model in which epigenetic reprogramming initiates coordinated remodeling of tumor, stromal, and immune compartments that ultimately support effective CD8 T-cell-mediated antitumor immunity. By integrating EMis with anti-GD2, anti-CD40, and checkpoint immunotherapy, this strategy overcomes multiple barriers that limit adaptive immune responses in HR-NBL. More broadly, these findings identify CD40 agonism together with epigenetic reprogramming as a potential means to reshape the NBL ecosystem and provide a framework for combining epigenetic and immune-based therapies in immunologically cold pediatric cancers.

## Acknowledgements.

This work was supported Midwest Athletes Against Childhood Cancer, the University of Wisconsin Carbone Cancer Center and research grants from the Hyundai Hope on Wheels Foundation, the Hartwell Foundation, Alex’s Lemonade Foundation, and by public health service grants R35-CA197078, and P01 CA250972 from the National Cancer Institute.

## Extended Figure Legends

**Extended Figure 1.**
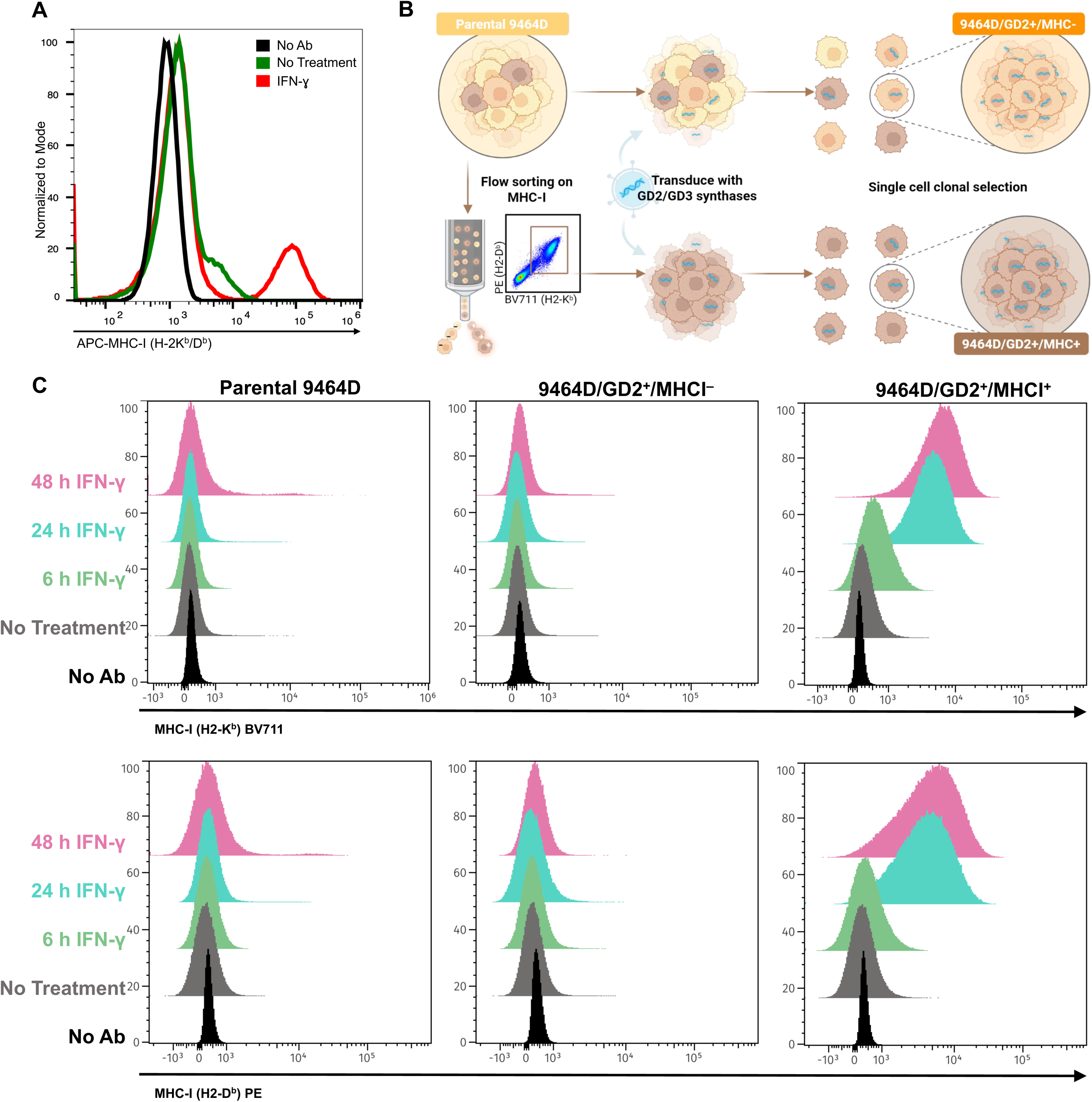
Generation of MHC-I non-inducible NBL cell lines. **A)** Parental 9464D exhibit bimodal expression of MHC-I after culture with IFN-γ^18^ **B)** To generate the 9464D/GD2^+^/MHC-I variant, 9464D cells were transduced with GD2 synthase and selected using puromycin resistance, followed by transduction with GD3 synthase and selection using blasticidin resistance, and then single-cell cloned. **C)** For the 9464D/GD2^+^/MHC-I^+^ variant, 9464D cells were stimulated with IFN-γ and sorted for MHC-I^+^ expression. These cells were then transduced with GD2 synthase and selected using puromycin resistance, followed by transduction with GD3 synthase and selection using blasticidin resistance, and then single cell cloned. **D**) The expression of MHC-I (H2-K^b^ and H2-D^b^) was assessed by flow cytometry at 6, 24, and 48 h following IFN-γ stimulation.

**Extended Figure 2.**
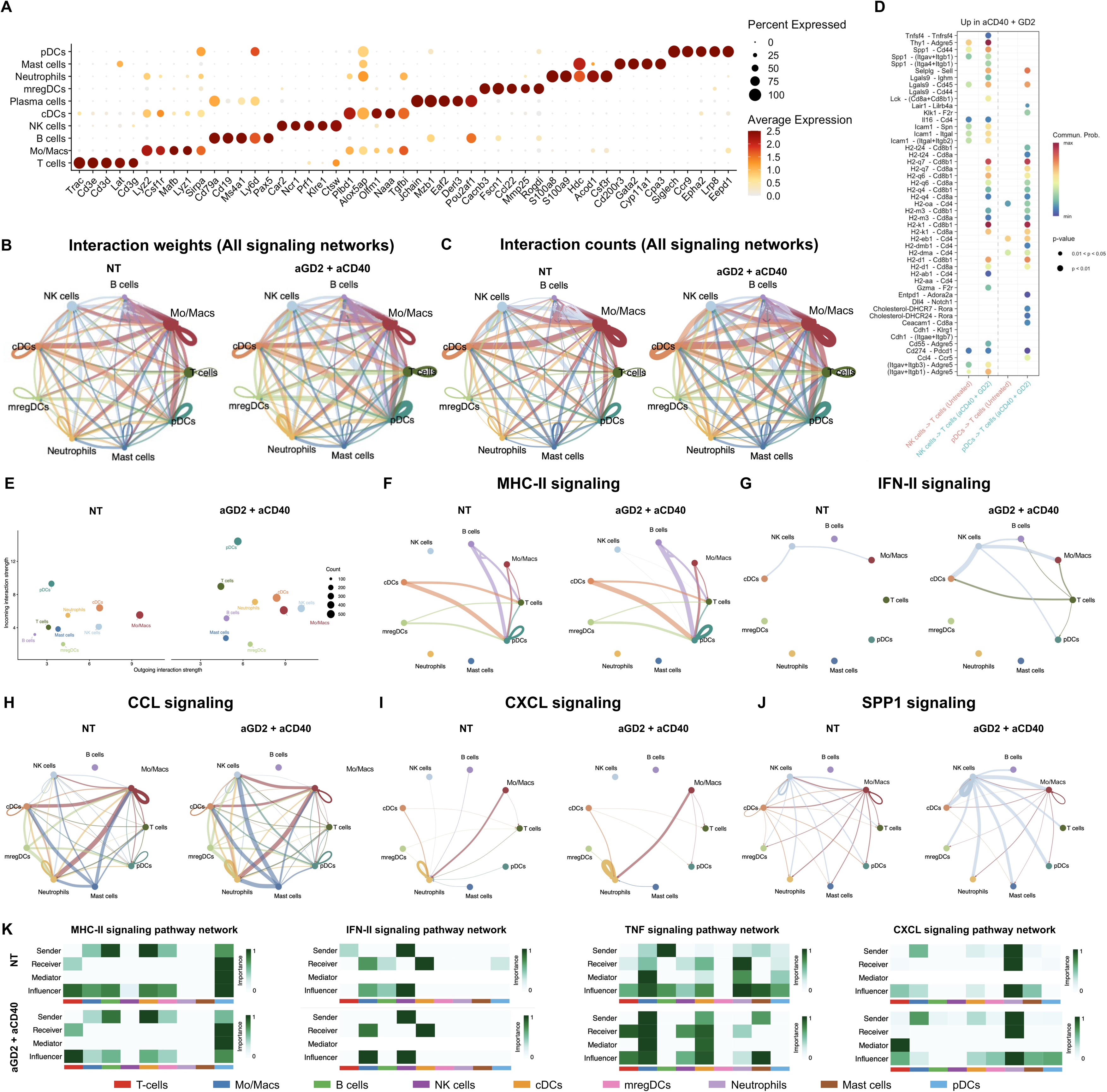
CellChat analysis of predicted immune-cell communication following aGD2+aCD40 treatment. **A)** Expression of canonical lineage marker genes across the ten clusters of tumor-infiltrating immune populations identified by scRNA-seq. **B,C)** Aggregated intercellular communication networks in untreated (left) and aGD2+aCD40-treated (right) tumors, weighted by interaction strength (B) and by the number of inferred interactions (C); edge width is proportional to the plotted metric and node size to the number of cells. **D)** Ligand-receptor pairs up-regulated with aGD2+aCD40 treatment, for NK cell to T-cell (left of the dashed line) and pDC to T-cell (right) interactions. Each pair is plotted once per condition within a block (untreated, left; treated, right), so treatment effects are read across adjacent columns rather than from a single differential value. Dot color, communication probability (single scale for all columns); dot size, significance (small, 0.01 < P < 0.05; large, P < 0.01); no dot, no significant inferred communication in that condition. Pair selection was applied across the comparison as a whole rather than separately within each block, so some pairs shown are unchanged or reduced in a given block and some have no significant interaction in any column shown here. **E)** Outgoing versus incoming interaction strength for each immune population in untreated (left) and aGD2+aCD40-treated (right) tumors; dot size reflects the number of inferred interactions. **F-J)** Inferred signaling networks for MHC-II (F), IFN-II (G), CCL (H), CXCL (I), and SPP1 (J) in untreated (left) and aGD2+aCD40-treated (right) tumors. **K)** Network-centrality analysis identifying each population as sender, receiver, mediator, or influencer for the MHC-II, IFN-II, TNF, and CXCL pathways in untreated (top) and aGD2+aCD40-treated (bottom) tumors.

**Extended Figure 3.**
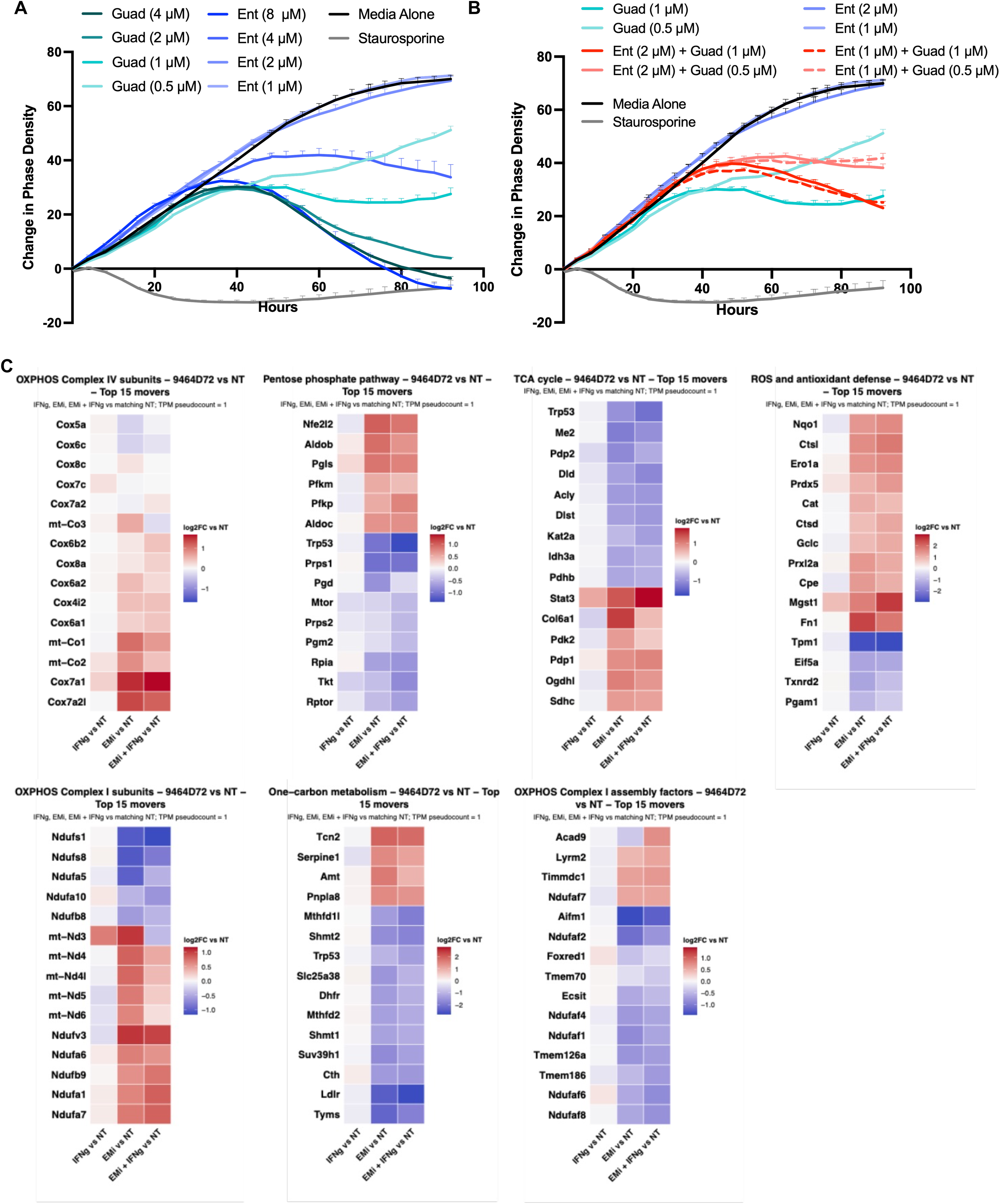
Selection of EMi concentrations and transcriptomic effects in 9464D/GD2^+^/MHC-I^−^ cells. **A)** To determine the *in vitro* sensitivity of 9464D/GD2 /MHC-I cells to guadecitabine and entinostat, cells were treated with dose titrations of guadecitabine (0.5, 1, 2, and 4 μM) or entinostat (1, 2, 4, and 8 μM), and tumor cell growth was monitored using IncuCyte live-cell imaging. **B)** Based on the dose-response curves obtained from individual guadecitabine and entinostat treatments, combinations of guadecitabine and entinostat were evaluated to identify concentrations that permitted continued cell proliferation while enabling assessment of epigenetic reprogramming. Guadecitabine (1 μM) and entinostat (2 μM) were selected for subsequent studies. **C)** Gene expression changes were evaluated in 9464D/GD2 /MHC-I cells following treatment with IFN-γ, EMis [guadecitabine (1 μM) + entinostat (2 μM)], or EMis + IFN-γ compared with untreated cells. Bulk RNA-seq analysis demonstrated that treatment with EMis, alone or in combination with IFN-γ, altered the expression of genes associated with multiple metabolic pathways relative to untreated cells.

**Extended Figure 4.**
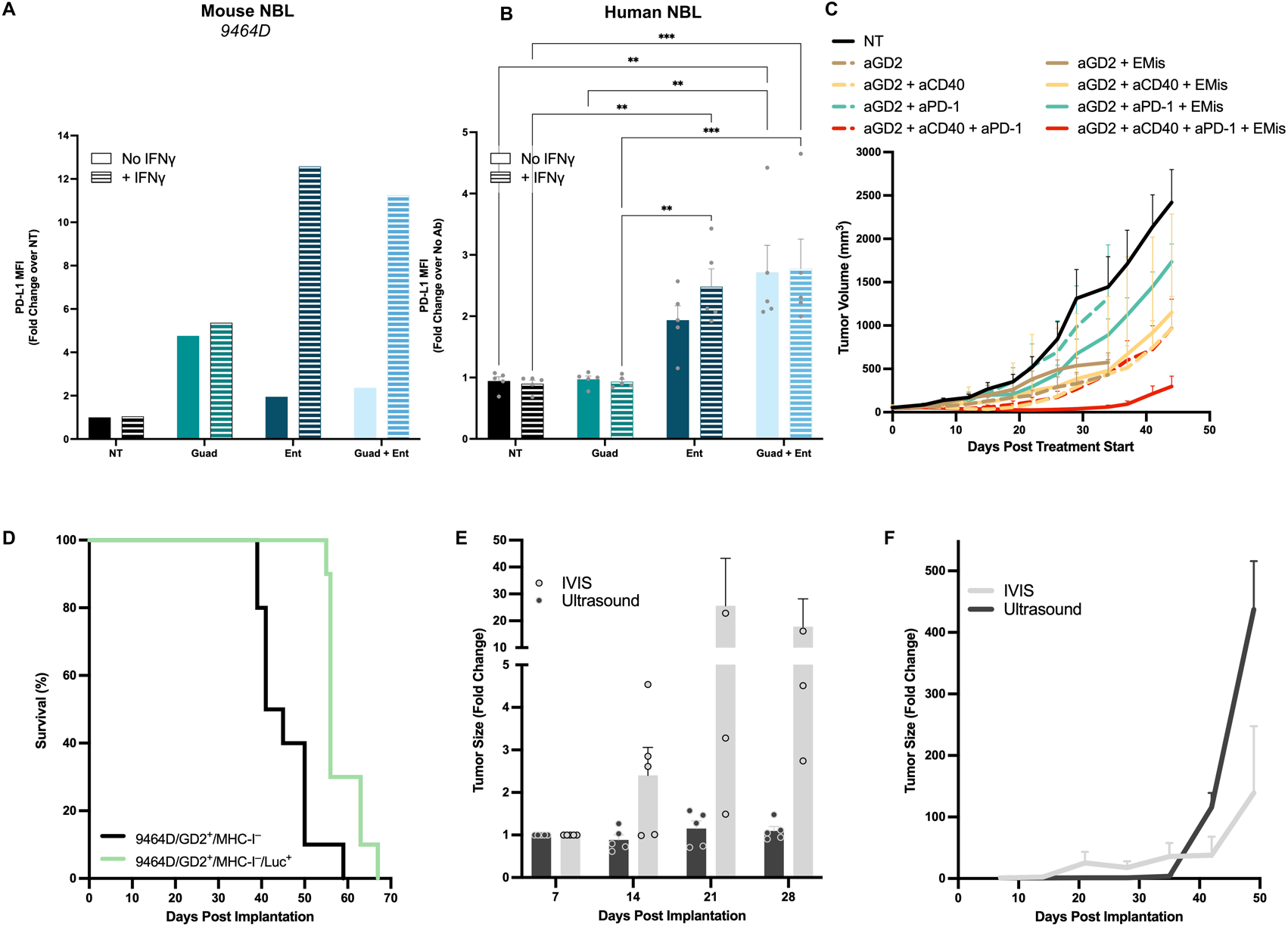
EMis and IFN-γ upregulate PD-L1 on NBL. **A,B)** Flow cytometric analysis demonstrated increased PD-L1 expression following treatment with guadecitabine (1 μM) and entinostat (2 μM) in combination with IFN-γ stimulation in 9464D/GD2 /MHC-I cells (**A**) and in five human neuroblastoma cell lines (LA-N-1, LA-N-5, CHLA-20, NB1691, and NGP) (**B**). In **B**, each dot represents an individual human neuroblastoma cell line. **C)** In mice bearing 9464D/GD2 /MHC-I tumors, the greatest antitumor activity was observed following treatment with aGD2+aCD40+aPD-1+EMis. Data shown are pooled from three independent experiments. Treatment groups aGD2, aGD2+aPD-1, and aGD2+EMis were evaluated in a single experiment, whereas NT, aGD2+aCD40, aGD2+aCD40+EMis, aGD2+aPD-1+EMis, aGD2+aCD40+aPD-1, and aGD2+aCD40+aPD-1+EMis were evaluated across 3 independent experiments. D-F) 9464D/GD2 /MHC-I cells were transduced to express luciferase (9464D/GD2 /MHC-I /luc) to facilitate earlier detection of orthotopic tumor establishment. Mice bearing 9464D/GD2 /MHC-I /luc tumors exhibited prolonged survival compared with mice bearing parental 9464D/GD2 /MHC-I tumors, suggesting slower tumor growth in the luciferase-expressing variant (**D**). 9464D/GD2 /MHC-I /luc tumors were detectable by IVIS imaging approximately 10 days after implantation, whereas tumors were not detectable by ultrasound until approximately day 20 (**E**). Longitudinal monitoring demonstrated that ultrasound provided a more reliable measure of tumor progression at later time points, as IVIS signal reached a plateau as tumors advanced (**F**).

**Extended Figure 5.**
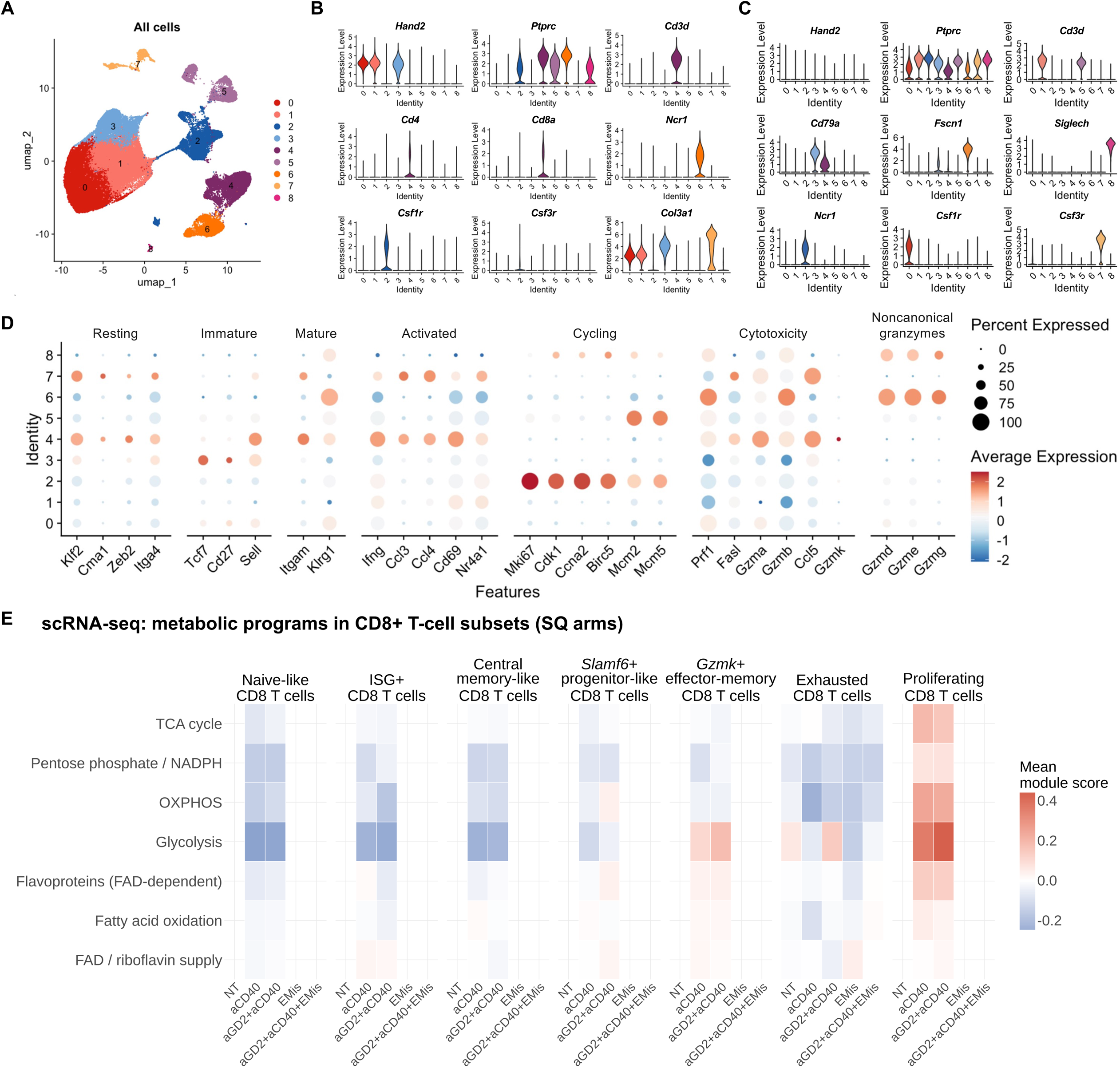
Cellular composition predicted by Single-cell RNA-sequencing, NK-cell states, and CD8^+^ T-cell metabolic programs. **A)** UMAP of all cells recovered from 9464D/GD2 /MHC-I flank tumors six days after treatment initiation across the five scRNA-seq arms, colored by unsupervised cluster. **B,C)** Violin plots of canonical lineage genes used to assign major compartments (*Hand2*, tumor; *Ptprc*, immune; *Cd3d*, *Cd4* and *Cd8a*, T-cells; *Ncr1*, NK cells; *Csf1r*, mononuclear phagocytes; *Csf3r*, neutrophils; *Col3a1*, fibroblasts) (**B**) and to resolve immune sublineages (*Cd79a*, B cells; *Fscn1*, mregDCs; *Siglech*, pDCs) (**C**). **D)** Dot plot of the marker and module genes used to annotate NK-cell clusters, grouped by resting, immature, mature, activation, cycling, cytotoxicity and non-canonical granzyme programs. **E)** Mean module scores for metabolic programs (TCA cycle, pentose phosphate/NADPH, OXPHOS, glycolysis, FAD-dependent flavoproteins, fatty acid oxidation, and FAD/riboflavin supply) across CD8 T-cell subsets and treatment arms. Glycolytic and TCA-cycle programs were largely restricted to the proliferating CD8 T-cell subset.

**Extended Figure 6.**
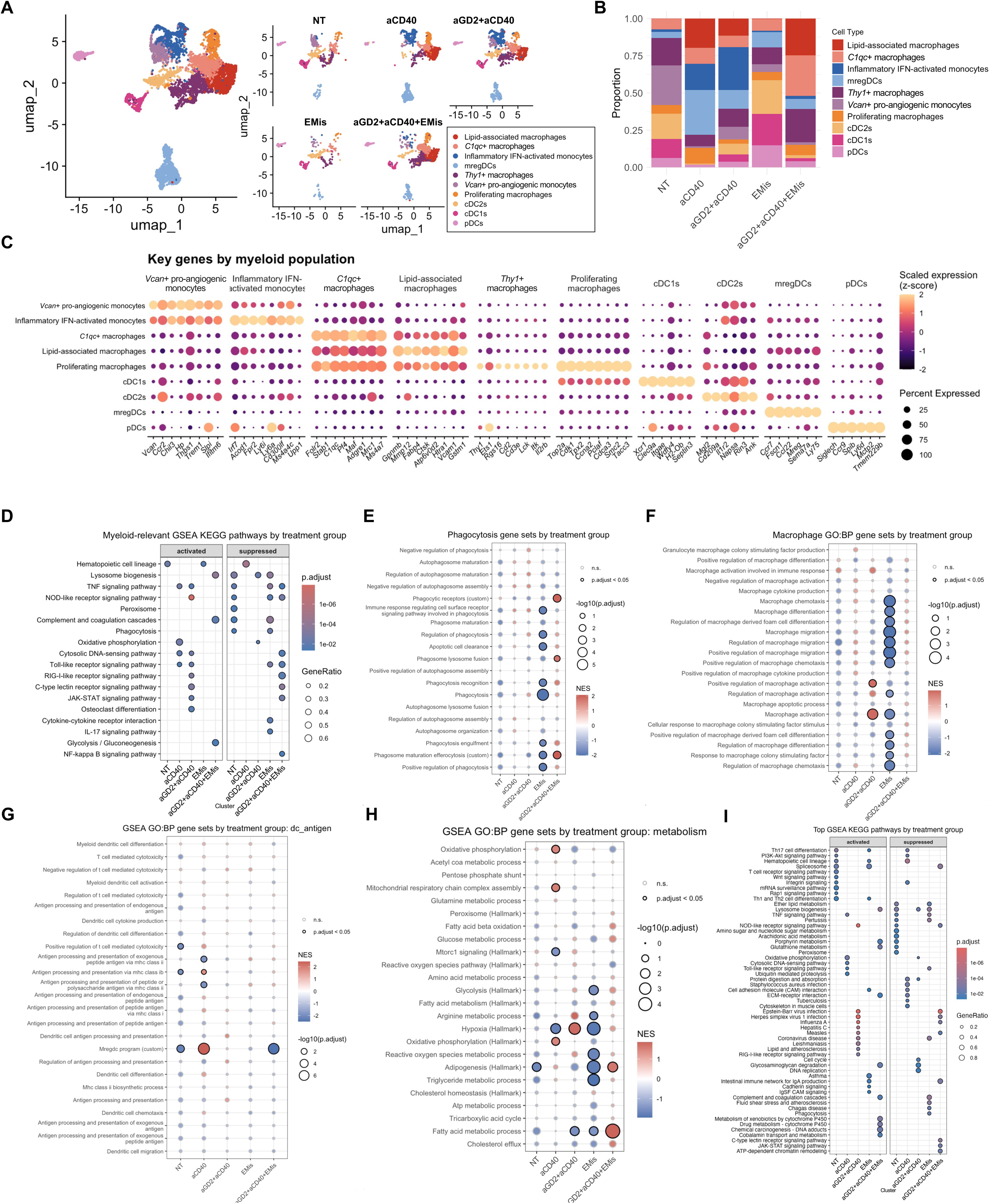
Immunotherapy with EMis remodels the myeloid compartment. **A)** UMAP of tumor-infiltrating myeloid cells shown in aggregate (left) and split by treatment arm (right), colored by annotated subset. **B)** Proportion of each myeloid subset within the myeloid compartment for each treatment arm. **C)** Dot plot of marker genes defining each myeloid population. **D)** Myeloid-relevant KEGG pathways enriched or depleted by GSEA as activated or suppressed in each treatment arm. **E,F)** GSEA of phagocytosis-associated gene sets (**E**) and macrophage-associated gene ontology (GO) biological process gene sets (**F**) by treatment arm, compared to the rest of the treatment groups. **G)** GSEA of dendritic-cell and antigen-presentation GO biological process gene sets. **H)** GSEA of metabolic GO biological process and Hallmark gene sets. **I)** Top KEGG pathways activated or suppressed in each treatment arm. In **E-H**, dot color indicates the normalized enrichment score (NES), and dot size indicates -log (adjusted *P*); outlined dots denote adjusted *P* < 0.05.

**Extended Figure 7.**
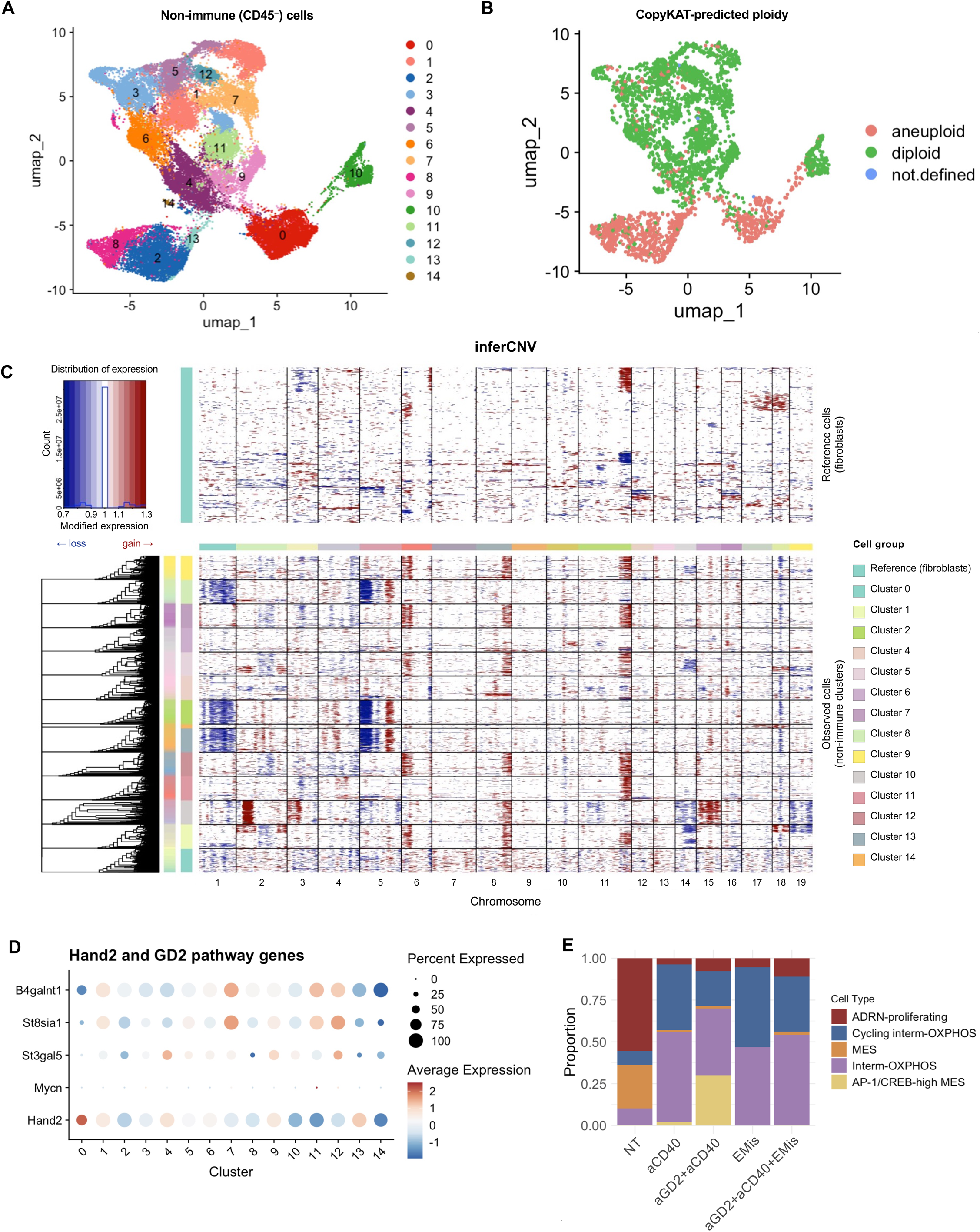
Identification and transcriptional characterization of malignant cells in scRNA-seq data. **A)** UMAP of cells within the non-immune compartment, colored by unsupervised clusters. **B)** copyKAT-based classification of each cell as aneuploid, diploid, or not defined, projected onto the same UMAP. Cells predicted to be aneuploid were characterized as tumor cells for downstream analyses **C)** inferCNV heatmap of chromosome-level relative expression across CD45 cells, using the non-malignant stromal clusters as the reference (top) and the remaining CD45 cells as observations (bottom), hierarchically clustered and annotated by cluster identity. Large-scale gains (red) and losses (blue) were confined to the *Hand2*-high clusters, whereas stromal clusters showed comparatively flat profiles, supporting the assignment of the Hand2-high clusters as malignant. **D)** Expression of *Hand2*, *Mycn*, and GD2-synthesis pathway genes (*B4galnt1*, *St8sia1*, *St3gal5*) across clusters. **E)** Proportion of each tumor cell state (ADRN-proliferating, cycling intermediate-OXPHOS, intermediate-OXPHOS, MES, and AP-1/CREB-high MES) per treatment arm, showing loss of ADRN-proliferating and MES states and enrichment of intermediate-OXPHOS states following treatment, although AP-1/CREB-high MES cells were expanded in aGD2+aCD40-treated tumors.

## METHODS

### Cell Lines

All cell lines used in this study were authenticated by LabCorp in July 2026. Mycoplasma testing was performed routinely by PCR.^45^ The 9464D murine HR-NBL cell line (obtained from Jon Wigginton, National Cancer Institute) was derived from spontaneous NBLs arising in Th-MYCN transgenic mice on a C57BL/6 background and was originally developed by William A. Weiss.^18^ To generate GD2-expressing variants with distinct MHC-I inducibility, parental 9464D cells were transduced with GD2 synthase and selected using puromycin resistance, followed by transduction with GD3 synthase and selection using blasticidin resistance. The resulting cells were single-cell cloned to generate the 9464D/GD2 /MHC-I variant. To generate the 9464D/GD2 /MHC-I variant, parental 9464D cells were first stimulated with IFN-γ and sorted for MHC-I expression, followed by sequential GD2 and GD3 synthase transduction, antibiotic selection, and single-cell cloning (Extended Data Fig. 1).^19, 20^ Cells were cultured in DMEM supplemented with 10% fetal bovine serum (FBS), 2 mM L-glutamine, 1 mM sodium pyruvate, 1X MEM non-essential amino acids, 100 U/mL penicillin, and 100 μg/mL streptomycin. Cells were periodically maintained under selection with puromycin (6 μg/mL) and blasticidin (7.5 μg/mL) to retain GD2 and GD3 synthase expression.

The TAM6 murine NBL cell line (obtained from John Anderson-University College London and Louis Chesler-The Royal Marsden Hospital, London, UK) is a chemotherapy-resistant model established from a spontaneous tumor arising in a female Th-MYCN+/−/ALKF1174L mouse on a 129SvJ/X1 background.^46^ TAM6 cells were cultured as suspension spheres in DMEM/F12 supplemented with 15% FBS, B27 supplement (1X), β-mercaptoethanol (0.05 mM), recombinant human EGF (0.01 μg/mL), and recombinant human bFGF (0.015 μg/mL). Prior to *in vivo* implantation, viable cells were enriched by Ficoll separation.^5^

Human NBL cell lines NGP, LA-N-1, LA-N-5, NB1691, and CHLA-20 were used for *in vitro* studies. NGP was kindly provided by John Maris (Children’s Hospital of Philadelphia), and LA-N-1 and LA-N-5 were provided by Patrick Reynolds (Texas Tech University). LA-N-1, LA-N-5, NB1691, and NGP cells were cultured in RPMI-1640 supplemented with 10% heat-inactivated FBS, 2 mM L-glutamine, 100 U/mL penicillin, and 100 μg/mL streptomycin. CHLA-20 cells were cultured in DMEM supplemented with 10% FBS, 2 mM L-glutamine, 1 mM sodium pyruvate, 1X MEM non-essential amino acids, 100 U/mL penicillin, and 100 μg/mL streptomycin.

### In Vitro Analysis

#### MHC-I induction assays

Cells were stimulated with IFN-γ (100 U/mL) and harvested at 6, 24, or 48 h for analysis of MHC-I pathway induction by flow cytometry, western blotting, or quantitative PCR.

#### Epigenetic modifier inhibitor treatment

For dose-selection studies, 9464D/GD2 /MHC-I cells transduced with NLS-mKate2 were treated with escalating concentrations of guadecitabine (0.5-4 μM) with or without entinostat (1-8 μM). Cell proliferation was monitored using an IncuCyte S3 Live-Cell Analysis System. Staurosporine-treated cells served as a positive control for cytotoxicity, and untreated cells served as negative controls.

For bulk RNA-seq and flow cytometry, cells were treated with guadecitabine (1 µM) on day 1, 3, 5, +/- entinostat (2 µM) on day 5, +/- IFN-γ (100 U/ml) on day 5. Cells were harvested on day 7.

#### RNA Isolation and cDNA Synthesis

Total RNA was isolated using a TRIzol/RNeasy hybrid protocol. Briefly, cells were cultured as indicated and lysed in TRIzol reagent (Thermo Fisher Scientific). RNA was extracted using chloroform phase separation with Phase Lock Gel tubes, followed by purification using the RNeasy Mini Kit (Qiagen) according to the manufacturer’s instructions. Purified RNA was eluted in RNase-free water and stored at −80°C until use. cDNA was synthesized from 500 ng of total RNA using SuperScript IV VILO Master Mix (Thermo Fisher Scientific) according to the manufacturer’s protocol. cDNA was diluted 1:10 in nuclease-free water and stored at −20 °C.

#### Quantitative PCR (qPCR)

qPCR was performed using TaqMan Fast Advanced Master Mix (Thermo Fisher Scientific) on a QuantStudio 6 Flex Real-Time PCR System (Thermo Fisher Scientific). Gene expression was assessed using TaqMan assays for *H2-K1/H2-D1* (Mm04208017_m1), *Tap1* (Mm00443188_m1), *Tap2* (Mm01277033_m1), *Psmb9* (Mm00479004_m1), *B2m* (Mm00437762_m1), and *Nlrc5* (Mm01243039_m1). Expression levels were normalized to the endogenous reference genes *Actb* (Mm00607939_s1), *Gapdh* (Mm99999915_g1), and *Hprt* (Mm00446968_m1). Amplification was performed at 50°C for 2 min and 95°C for 2 min, followed by 40 cycles of 95°C for 2 s and 60°C for 20 s. Relative gene expression was calculated using the comparative Ct (2^-ΔΔCt^) method.

#### Bulk RNA-seq

Total RNA was isolated from 9464D/GD2 /MHC-I cells treated with media alone, IFN-γ, EMis (guadecitabine 1 µM + entinostat 2 µM), or EMis+IFN-γ. Libraries were prepared with the Illumina TruSeq RNA Sample Preparation Kit v2 following the manufacturer’s low-sample protocol. Poly-adenylated RNA was captured on oligo-dT magnetic beads over two rounds of purification and fragmented at 94°C for 8 min in Elute, Prime, Fragment Mix. First-strand cDNA was synthesized with random hexamers and SuperScript II, and second-strand cDNA with DNA polymerase I and RNase H. Double-stranded cDNA was end-repaired, 3’-adenylated, and ligated to indexed TruSeq adapters, and libraries were enriched by 15 cycles of PCR, with AMPure XP bead cleanup at each step. Libraries were sequenced at Novogene.

Transcript abundance was quantified using Salmon and normalized to transcripts per million (TPM). Transcript-level abundance estimates were aggregated to the gene level using tximport and GENCODE M38 mouse annotations. Treatment-associated changes in gene expression were calculated as log fold changes relative to the corresponding untreated control using a pseudocount of 1. Heatmaps of the predefined MHC-I antigen presentation and interferon response genes show treatment response, indicated by the log2 fold change of each gene relative to the medium-only control. The absolute expression heatmaps show the log2 (TPM+1) for each gene in each pooled library. The heatmaps were generated in R 4.5.3 from the gene level expression estimates in transcripts per million (TPM) collapsed by mouse gene symbol. The pre-defined gene panels represent successive steps in the MHC-I antigen presentation pathway (antigen processing, peptide transport, peptide loading and presentation). The interferon response panels comprise the interferon signaling and downstream transcriptional response genes. Each tile represents one gene under one treatment and was calculated as log2[(treatment TPM + 1)/(control TPM + 1)]. Positive and negative values indicated higher and lower expression, respectively, relative to the medium-only control. Genes with TPM ≥1 were tested for enrichment against Gene Ontology (GO) Biological Process and Molecular Signatures Database (MSigDB) gene-set collections. One-sided hypergeometric tests assessed overrepresentation in each direction (log2 fold change ≥ 1 or ≤ -1), and the eligible genes were annotated to each collection. The GO and GSEA dot plots show up to 10 terms per direction with FDR < 0.05.

Because RNA from each treatment condition was analyzed as a pooled library without independent biological replicates, treatment-associated transcriptional changes were evaluated descriptively using TPM-based expression estimates and log fold changes. Gene-set overrepresentation analyses were used to identify biological processes associated with these expression patterns. These analyses were considered exploratory and were not used to establish statistically significant differential gene expression between treatment conditions.

#### Western Blots

Cells were lysed in lysis buffer (20 mM HEPES (pH 7.4), 2 mM EGTA, 50 mM glycerol phosphate, 1% Triton X-100, 10% glycerol, 1 mM dithiothreitol) with protease and phosphatase inhibitor (Thermo Scientific). Protein concentrations were determined using a BCA Protein Assay (Thermo Fisher Scientific). Equal amounts of proteins were then resolved on 4-12% Bis-Tris gels (Thermo Fisher Scientific), followed by electro transfer to PVDF membranes (Millipore, Bedford, MA, USA). Membranes were blocked using 5% milk prior to incubation with primary antibodies against H2-K1 (1 μg/mL, PAB16017, Abnova), TAP1 (1:1000, PA5-116006, Invitrogen), PSMB9 (2 µg/ml, PA1-1960,

Invitrogen), β-actin (1:1000, 3700S, Cell signaling). Membranes were washed with TBST before stripping with Restore™ PLUS Western Blot Stripping Buffer (Thermo Scientific) for 15 min and re-blocked prior to incubation with NLRC5 antibody (1:1000, A16710, Abclonal). Signals were detected using HRP-conjugated secondary antibodies and enhanced chemiluminescence. Band intensity was quantified using ImageJ and normalized to β-actin.

### Animal Tumor Growth Studies

Male and female 5-7 week-old C57BL/6 mice were obtained from Taconic Biosciences (strain B6NTac) or bred at the University of Wisconsin-Madison animal facility. Male and female 5-7 week-old 129S4/SvJae mice were obtained from Jackson Laboratories (JAX stock #009104) or bred at the University of Wisconsin-Madison animal facility.

The mCherry-CD8α knock-in mouse (CD8-mCherry) was designed and generated by the University of Wisconsin-Madison Genome Editing (RRID:SCR_021070) and Animal Model (RRID:SCR_024797) Cores.^47^ Pronuclear microinjection was conducted into C57BL/6J embryos using a mixture of Cas9 protein, a long single-stranded donor template (IDT, Megamer ssDNA Fragment), and an *in vitro* transcribed sgRNA (TGCTGGTGGAGAGCACACCATGG) targeting the N-terminus of the CD8α coding sequence. The mCherry-P2A knock-in cassette resulted in a CD8 reporter allele, rather than an mCherry-CD8 fusion. Pups were sequenced using primers 1033 and 1185 (N-terminal) and 1034 and 800 available under a CC-BY-NC-ND 4.0 International license. (which was not certified by peer review) is the author/funder, who has granted bioRxiv a license to display the preprint in perpetuity. It is made bioRxiv preprint doi: https://doi.org/10.1101/2025.10.24.684274; this version posted October 26, 2025. The copyright holder for this preprint (C-terminal) followed by Sanger sequencing. A sequence-confirmed founder was identified, the founder was backcrossed to C57BL/6J to produce F1 progeny, and F1 progeny were similarly sequence confirmed. Animals used were 8-24 weeks of age.

After arrival, mice were allowed to acclimate to the facility for 1-2 weeks prior to tumor cell injection. All animal work was performed under an animal protocol approved by the Institutional Animal Care and Use Committee at the University of Wisconsin-Madison. A maximum of five mice were housed per cage. Standard chow and water were provided *ad libitum*. Enrichment (nesting material and igloo) was provided to all cages.

#### Flank Tumor Implantation and Tumor Growth Monitoring

9464D/GD2 /MHC-I flank tumors were engrafted by intradermal flank injection of 2×10^6^ tumor cells diluted in 100 µL phosphate buffed saline (PBS). Tumor growth was monitored via twice weekly caliper measurements. TAM6 flank tumors were injected by intradermal injection of 2×10^5^ cells in 100 µL in 50% Matrigel and 50% PBS. Tumor volume was determined using the calculation: 0.5 × width² × length. Mice were randomized into treatment groups when tumors reached enrollment size (15-50 mm^3^). Investigators measuring tumor growth once enrolled in treatment groups were blinded to the treatment mice received. Mice were euthanized when either the length or the width of a tumor reached 20 mm and tracked for survival.

#### Adrenal Gland Tumor Implantation and Tumor Growth Monitoring

Mice were anesthetized with isoflurane, and 5×10^5^ 9464D/GD2 /MHC-I or 2×10^5^ TAM6 cells in 10 μL HBSS were injected into the left adrenal gland under sterile conditions using a Hamilton syringe. The peritoneum and skin were closed with absorbable sutures, and mice received postoperative buprenorphine (0.04 mg/kg). Tumor growth was monitored by serial ultrasound imaging (Vevo 3100, VisualSonics), and tumor volumes were calculated as 0.5 × width² × length.

#### Treatment Administration

Each randomized group in any single experiment had equivalent starting tumor volumes. Mice were treated with 500 µg anti-CD40 (FGK 45.5 hybridoma) via IP injection on day 0. Agonistic aCD40 was obtained from the FGK 45.5 hybridoma (F. Melchers, Basel, Switzerland) and prepared as described. Anti-GD2 (14G2a) was administered IT or IP at 40 µg on days 3-7. The murine anti-GD2 mAb (14G2a) was obtained from Brunswick BioTechnetics through the NCI BRB Repository and BioXCell, Lebanon, NH. Guadecitabine (SelleckChem, cat.no. S7013 or Medchem, <u>929904-85-8</u>) at 1 mg/kg and entinostat (MedChem, cat. No. HY-12163) at 5 mg/kg were delivered IT or SQ on the abdomen on days 3-7 and 10-14. Anti-CTLA-4 (clone 9D9; Lytic Solutions) was given IP at 50 µg on days 7, 14, and 21, and anti-PD-1 (Bioxcell; LALA-PG (CP153)) was given IP at 100 µg on days 14, 21, and 28.

#### Depletion experiments

For immune cell depletion studies, depleting antibodies were administered beginning two days before treatment initiation. CD8 T-cells were depleted using anti-CD8α antibody (clone 2.43; Bio X Cell, BE0061) administered intraperitoneally at 50 μg per dose on days −2, 2, 5, 8, 12, 15, 18, and 22. CD4 T-cells were depleted using anti-CD4 antibody (clone GK1.5; Bio X Cell, BE0003-1) administered intraperitoneally at 200 μg per dose on days −2, 5, 12, and 18. NK cells were depleted using anti-NK1.1 antibody (clone PK136; Bio X Cell, BE0036) administered intraperitoneally at 200 μg per dose on days −2, 2, 5, 8, 12, 15, 18, and 22. Control mice received rat IgG isotype control antibody (Sigma-Aldrich) on the same schedule. For neutrophil depletion studies, mice received anti-Ly6G monoclonal antibody (clone 1A8; Bio X Cell, BE0075-1) at 500 μg per dose administered intraperitoneally every other day for a total of five doses, beginning two days before treatment initiation. Depletion of target immune cell populations was confirmed by flow cytometric analysis of peripheral blood.

### Flow Cytometry Sample Preparation and Acquisition

#### Tumor Disaggregation and Flow Cytometry

On day 8 post-treatment start, tumors were collected from mice. Tumors were manually disaggregated in petri dishes by chopping into ∼1 mm pieces using a scalpel. Tumors were transferred to 50 mL conical tubes containing 5 mL of complete RPMI 1640, 2.5 mg of collagenase type IV, 250 μg of DNase, and 1X protein transport inhibitor (PTI, eBioscience). Samples were further disaggregated by placing on a heated shaker at 37°C for 45 min. Final single-cell suspensions of tumor samples were obtained by passing through a 70 μm cell strainer. Separately, a spleen was collected from a mouse as a control sample for staining. Immune cells were isolated by pressing the spleen through a 70 μm cell strainer into a 50 mL conical tube using the plunger from a 3 mL syringe. Splenocytes were washed with 10 mL of PBS. For red blood cell lysis, splenocytes were first resuspended in 1 mL of sterile water with gentle vortexing for 10 s, after which 49 mL of PBS was added, and cells were centrifuged to remove wash. Tumor samples and splenocytes were resuspended in flow buffer (PBS + 2% FBS) with 1X PTI, kept on ice, and protected from light for 4-6 h. 3×10^6^ cells from each individual tumor sample were added to separate 5 mL flow tubes. Leftover tumor cells were pooled, mixed with splenocytes and used for “fluorescence minus one” control samples. For the live/dead control, 1.5×10^6^ cells were frozen at −20°C, thawed and then mixed with 1.5×10^6^ live cells. Samples were resuspended in PBS+PTI and stained with GhostRed780 Viability Dye (Tonbo Biosciences) for 30 min at 4°C, protected from light. Samples were washed with flow buffer+PTI and incubated with Fc block (<u>TruStain FcX</u>, BioLegend, #101319) for 5 min at room temperature to reduce nonspecific binding. Samples were stained with surface antibodies in Brilliant stain buffer (BD Biosciences) for 30 min at 4°C, protected from light. Samples were washed with flow buffer+PTI and fixed with fixation buffer (eBioscience, **#**00-5523-00) for 30 min at 4°C, protected from light. After being washed with 1X permeabilization buffer, samples were stained with intracellular antibodies in permeabilization buffer overnight at 4°C, protected from light. The following day, samples were washed once with permeabilization buffer and once with flow buffer. Samples were acquired on an Attune NxT flow cytometer (Thermo Fisher). Antibody panels can be found in supplemental materials (Supplementary Table 1. Macrophage Cell Panel; Supplementary Table 2. T and NK Cell Panel).

#### FlowJo Analysis

Data were standardized between timepoints using rainbow beads (Spherotech). Data were analyzed using FlowJo (v10.7.1; RRID:SCR_008520) and gates were determined using fluorescent minus one controls.

### *Ex Vivo* Live-Tumor Imaging

#### Optical metabolic imaging and second harmonic generation (SHG) collagen imaging

9464D/GD2^+^/MHC tumors were established in CD8-mCherry reporter mice to facilitate *ex vivo* live tumor metabolic and collagen imaging. Once tumors were established (∼35 mm^3^, 2-3 weeks after inoculation), pretreatment baseline imaging was performed and treatment was initiated (day 0, n=2). On days 3, 10, and 17, non-treated control mice (n=3) and mice treated with IMT+EMis (n=4) were euthanized and tumors were immediately excised. Excised tumors were secured to an imaging dish with PBS coupling and tape and imaging was complete within two hours post-euthanasia to accurately capture cellular metabolism. This baseline is based on our previous work showing *ex vivo* metabolism remains statistically identical to *in vivo* metabolism for up to 12 h post-euthanasia.^48^ Imaging was performed as one biological replicate.

Autofluorescence imaging was performed on a custom-built multi-photon microscope (Bruker) using an ultrafast femtosecond laser (Ultrafast Coherent Chameleon Ultra II, InSight DS+). Fluorescence lifetime imaging microscopy (FLIM) measurements were collected with time-correlated single photon counting electronics (Becker & Hickl). Fluorescence emission, in FLIM mode, was detected simultaneously in three channels using bandpass filters of 466/40 nm (NAD(P)H), 514/30 nm (FAD), and 650/45 nm (mCherry) prior to detection with three GaAsP photomultiplier tubes (Hamamatsu). All three fluorophores were simultaneously excited using a previously reported wavelength mixing approach. During wavelength mixing in FLIM mode, power was maintained at 1.2-2.1 mW for the 750 nm laser and 3.4-4.6 mW for the 1041 laser.

For SHG imaging, a 1041 laser was used to excite both mCherry (CD8^+^ T-cells) and collagen with power at 2.0-4.8 mW. Emission was detected simultaneously in two channels using bandpass filters of 514/30 nm (collagen) and 590/50 (mCherry), a4.8 μs pixel dwell time and 60 s integration time. All images were acquired with a 40X/1.15 NA water-immersion objective (Nikon) at 512×512-pixel resolution and an optical zoom of 1.0. Intensity and lifetime images were acquired to sample metabolic behavior of 9464D-GD2 tumor cells and CD8 T-cells plus collagen fiber morphology across 7-11 fields of view and multiple depths within each tumor.

#### Optical metabolic image analysis

The fluorescence lifetimes of free and protein-bound NAD(P)H and FADalong with their weights can be recovered with a two-exponential fit function. Therefore, fluorescence lifetime decays for both NAD(P)H and FAD were fit to an established bi-exponential function in FLIM Playground.^49^

The fluorescence lifetime endpoints τ_1_, τ_2_, α_1_, and α_2_ were calculated from the fitted model for both NAD(P)H and FAD, along with the optical redox ratio. For NAD(P)H, τ_1_ corresponds to free lifetime and τ_2_ corresponds to protein-bound lifetime, and weights (α_1_, α_2_) correspond to the fraction of free and protein-bound NAD(P)H, respectively. Conversely, for FAD, τ_1_ corresponds to the protein-bound lifetime and τ_2_ corresponds to the free lifetime. An instrument response function was measured using SHG (900 nm excitation) from urea crystals for input into the decay fit procedure, which used a weighted least squares (WLS) regression. Intensity values were calculated by integrating fluorescence decay during FLIM imaging.

Automated single cell segmentation was performed with Cellpose, with manual corrections made as needed using the Napari viewer in a custom Python script. Single tumor cells were identified, circled, and segmented as whole cells (nuclei and cytoplasm captured) using NAD(P)H intensity images. Single CD8 T-cells were identified, circled, and segmented as whole cells using mCherry intensity images. The resulting segmented images were saved as masks. Using these masks and the raw images, cell size and morphology as well as fluorescence lifetime variables and redox ratio values were analyzed for individual cells. Fluorescence lifetime variables were calculated on a region of interest or cell level, with a single decay curve for each individual cell. Calculations were performed using FLIM Playground.

#### Second harmonic generation collagen image analysis

CT-FIRE^50^ was used to extract single-fiber features such as collagen straightness, length, and width at the individual fiber level. CT-FIRE was designed to operate at a single curvelet level. Collagen straightness is defined here as the distance between the collagen fiber endpoints divided by the distance along the path of the fiber. A straightness value of 1 indicates a perfectly straight fiber, while a straightness value of 0 indicates a highly curly fiber. The length parameter measured the distance along the fiber from one end to the other while the width was the average width along the fiber. Both length and width were measured in pixels. CurveAlign^51^ was used to quantify bulk collagen features, including the collagen coefficient of alignment and density from SHG images. These metrics were calculated at the field of view (FOV) level as they are dependent on all curvelets within the FOV. Eight-bit SHG collagen images were imported into CurveAlign, and the fraction of coefficients to keep was set to 0.04. CurveAlign was used to calculate the coefficient of alignment for each FOV on a scale between 0 (unaligned) and 1 (fully aligned collagen fibers). CurveAlign was also used to calculate the density of collagen within the FOV, which required a region of interest (ROI) analysis. The entire FOV was set as the ROI, the threshold was set to 15 based on optimization calculations to remove as much background as possible, and the CurveAlign density parameter was calculated as the number of pixels within the FOV that were above the threshold. The CurveAlign density was divided by the total FOV area (in pixels), resulting in a true density value between 0 (no pixels in the FOV contain vollagen fibers) and 1 (all pixels contain collagen fibers). CT-FIRE and CurveAlign were used to analyze each collagen fiber at the individual curvelet level for pretreatment, non-treated control, and treated mice.

### Single-cell RNA sequencing

#### Experimental design

9464D/GD2^+^/MHC tumors were established and treated as previously described. 10-12 mouse tumors were pooled for each treatment group.For the NT and EMis groups, CD45 and CD45 fractions were processed and sequenced as separate libraries and recombined *in silico*; samples from other treatment groups were captured as single libraries. CD45 cells were enriched using the STEMCELL Technologies EasySep Mouse TIL (CD45) Positive Selection Kit. Libraries were sequenced on Illumina’s NovaSeq X Plus at Novogene. Raw sequencing reads were processed by CellRanger (v.9.0.0) with default parameters, which was also used to perform sample demultiplexing, barcode processing, and read alignment to the mm10-2020-A murine reference genome. For each treatment arm, tumors from 10–12 mice were pooled before single-cell library preparation. Consequently, individual cells were treated as observational units for transcriptional characterization rather than independent biological replicates. Comparisons of cell-state composition, transcriptional programs, and inferred cell-cell communication were interpreted as exploratory analyses of treatment-associated patterns. Statistical analyses performed at the individual-cell level were not considered evidence of treatment effects across independent biological replicates.

#### Preprocessing and quality control

Filtered cell-by-gene matrices were used for downstream analysis in R with Seurat (v4.3.0). Genes detected in fewer than 10 cells and cells with fewer than 200 detected genes were excluded; mitochondrial content was calculated from genes matching the pattern “^mt-” and cells with 20% or more mitochondrial reads were removed. Counts were log-normalized, 3,000 variable features were selected by the vst method, and the data were scaled before principal-component analysis. Doublets were removed using ScDblFinder. Libraries were merged on the intersection of detected genes with sample-prefixed cell barcodes, and batch effects across libraries were corrected with Harmony on the library of origin. For the whole-object clustering, a shared-nearest-neighbor graph was built on the first 30 Harmony components, and UMAP embeddings were computed on the first 20. Within each re-clustered compartment, neighbors and UMAP used 20 dimensions. Clustering resolutions were selected by inspecting a clustree across resolutions 0.1-1.0. The tumor and fibroblast objects were integrated on treatment arm rather than on library of origin.

#### Compartment subsetting and clustering

Immune, non-immune, stromal, and tumor compartments were subsetted from the integrated object and independently re-processed (variable-feature selection, scaling, PCA, Harmony, neighbors, UMAP, clustering. Cluster markers were identified with FindAllMarkers using the Wilcoxon rank-sum test, restricted to positive markers, with min.pct = 0.1 and a log fold-change threshold 0.25, and ranked by the difference in detection rate between the cluster and all other cells (pct.1 -pct.2). Subsets were annotated by combining cluster markers with AddModuleScore-based scoring of curated gene modules and inspection of canonical lineage genes.

#### Gene modules

CD8 T-cell subsets were scored with the following modules: naïve-like (*Tcf7*, *Lef1*, *Ccr7*, *Satb1*, *S1pr1*, *Sell*, *Il4ra*, *Rgs10*); ISG (*Isg15*, *Ifit1*, *Ifit3*, *Irf7*, *Rtp4*, *Oas2*, *Igtp*, *Stat1*); central memory-like (*Sell*, *Il7r*, *Id3*, *Bcl2*, *Eomes*, *Nrarp*, *Txk*, *Sgk1*); progenitor-like (*Tcf7*, *Slamf6*, *Itgae*, *Icos*, *Ikzf2*, *Ctla4*, *Dpp4*, *Il7r*); *Gzmk* effector-memory (*Gzmk*, *Gzma*, *Ccl5*, *Prf1*, *Ifng*, *Ccr5*, *Cd38*, *Havcr2*); exhausted (*Tox*, *Pdcd1*, *Nr4a2*, *Cxcr6*, *Maf*, *Lag3*, *Entpd1*, *Fgl2*); and proliferating (*Mki67*, *Top2a*, *Birc5*, *Tyms*, *Tk1*, *Pclaf*, *Mcm5*, *Ccnb2*). NK-cell subsets were scored with resting/splenic-reference (*Klf2*, *Cma1*, *Zeb2*, *Itga4*, *Klrc2*), immature maturation (*Tcf7*, *Cd27*, *Sell*), mature maturation (*Itgam*, *Klrg1*), activation (*Ifng*, *Ccl3*, *Ccl4*, *Cd69*, *Nr4a1*), cycling (*Mki67*, *Cdk1*, *Ccna2*, *Birc5*, *Mcm2*, *Mcm5*), cytotoxicity (*Prf1*, *Fasl*, *Gzma*, *Gzmb*, *Ccl5*, *Gzmk*), and non-canonical granzyme (*Gzmd*, *Gzme*, *Gzmg*) modules. Non-immune cells were assigned using adrenergic NBL, shared neuronal, fibroblast, pericyte, smooth-muscle, endothelial, lymphatic-endothelial, Schwann-cell, immune, and cycling modules, requiring at least three detected genes per module. Metabolic programs in CD8 T-cells (**Extended Data Fig. 5E**) were scored with modules for FAD-dependent flavoproteins (*Sdha*, *Sdhb*, *Dld*, *Etfa*, *Etfb*, *Etfdh*, *Acadm*, *Acadl*, *Acadvl*, *Acads*, *Ivd*, *Gcdh*, *Dhodh*, *Gpd2*, *Txnrd1*, *Txnrd2*, *Gsr*, *Aifm1*), FAD/riboflavin supply (*Slc52a2*, *Rfk*, *Flad1*, *Slc25a32*), fatty acid oxidation (*Cpt1a*, *Cpt2*, *Acadm*, *Acadl*, *Acadvl*, *Hadha*, *Hadhb*, *Echs1*, *Acaa2*, *Ppara*), the TCA cycle (*Cs*, *Aco2*, *Idh2*, *Idh3a*, *Ogdh*, *Sdha*, *Fh1*, *Mdh2*), oxidative phosphorylation (*Ndufa4*, *Ndufb8*, *Ndufs1*, *Sdhb*, *Uqcrc1*, *Cox5a*, *Cox6a1*, *Atp5a1*, *Atp5b*), glycolysis (*Slc2a1*, *Hk2*, *Pfkl*, *Aldoa*, *Gapdh*, *Pgk1*, *Eno1*, *Pkm*, *Ldha*), and the pentose phosphate pathway/NADPH (*G6pdx*, *Pgd*, *Tkt*, *Taldo1*, *Idh1*, *Me1*, *Nnt*). Module scores were averaged within each subset and treatment arm, and subset-by-arm groups containing fewer than 15 cells were excluded.

#### Identification of tumor cells

Copy-number analyses were restricted to CD45 cells. Aneuploidy was predicted at single-cell resolution with copyKAT, using the non-malignant stromal clusters as the diploid reference; each cell was classified as aneuploid, diploid, or not defined (**Extended Data Fig. 7B**). Chromosome-level copy-number profiles were visualized with inferCNV, using the same stromal clusters as the reference population (**Extended Data Fig. 7C**). Clusters that were predicted to be aneuploid and *Hand2*-high were designated malignant and were carried forward as the tumor object.

#### Cell-cell communication analysis

Intercellular signaling was inferred with CellChat using the full mouse CellChatDB. Cell types represented by fewer than 10 cells in either group were excluded, and the remaining cell types were down-sampled so that each was represented by the same number of cells in both groups; this equalization is required for the interaction counts in **Extended Data Fig. 2B, C** to be comparable between groups. For the differential communication heatmap in **Fig. 1G**, communication probabilities with a CellChat *P* ≥ 0.05 were set to zero, summed across ligand–receptor pairs for each sender-receiver pair, and expressed as a log fold change between treated and untreated tumors using a pseudocount of 5% of the median non-zero value. Each sender–receiver pair was tested by a paired Wilcoxon signed-rank test across ligand–receptor pairs (requiring at least five informative pairs), with Benjamini-Hochberg (BH) correction across all pairs. All CellChat outputs are computational inferences drawn from transcript co-expression and identify candidate axes that require experimental validation.

#### Gene-set enrichment analysis

Enrichment analyses (**Extended Data Fig. 6D-I**) were performed on the macrophage, monocyte and dendritic-cell object with cells grouped by treatment arm. For each arm, genes were ranked by average log fold change from a one-versus-rest comparison against all cells of the remaining arms (FindMarkers, Wilcoxon rank-sum test, logfc.threshold = 0, min.pct = 0.1), and the five ranked lists were tested together with clusterProfiler compareCluster (minGSSize = 10, maxGSSize = 500, Benjamini-Hochberg adjustment). Gene sets were retrieved with msigdbr for *Mus musculus*. Phagocytosis sets (**Extended Data Fig. 6E**) comprised GO biological process sets whose names matched PHAGOCYT, PHAGOSOME, ENGULFMENT, APOPTOTIC_CELL_CLEARANCE or EFFEROCYT, together with two curated sets (phagocytic receptors; phagosome maturation and efferocytosis machinery). Macrophage sets (**Extended Data Fig. 6F**) comprised GO biological process sets matching MACROPHAGE. Dendritic-cell and antigen-presentation sets (**Extended Data Fig. 6G**) comprised GO biological process sets matching DENDRITIC_CELL, ANTIGEN_PROCESSING_AND_PRESENTATION, MHC_CLASS_I, MHC_CLASS_II, T_CELL_MEDIATED_CYTOTOXICITY or T_CELL_COSTIMULATION, together with curated mregDC-program and cDC1-identity sets. Metabolic sets (**Extended Data Fig. 6H**) comprised 21 named GO biological process terms together with nine Hallmark metabolic sets. For **Extended Data Fig. 6E-H**, GSEA was run with pvalueCutoff = 1 so that every set is plotted for every arm, with significance shown by the dot outline; dot fill indicates the normalized enrichment score and dot size -log (adjusted *P*). Where more sets were returned than could be displayed, the 25 sets with the lowest adjusted *P* in any arm are shown, ordered by mean normalized enrichment score.

KEGG analyses (**Extended Data Fig. 6D** and **I**) used the same ranked lists after conversion of gene symbols to Entrez identifiers (bitr, org.Mm.eg.db), retaining one entry per symbol and per identifier, and were run with compareCluster (fun = “gseKEGG”, organism = “mmu”, minGSSize = 10, maxGSSize = 500, pvalueCutoff = 0.05, Benjamini–Hochberg adjustment). **Extended Data Fig. 6D** was restricted to 24 curated myeloid-relevant KEGG pathways and shows the eight most significant pathways per arm in each direction; **Extended Data Fig. 6I** was unrestricted and shows the 10 most significant per arm in each direction. Both are drawn with the clusterProfiler dot plot faceted by activation direction, in which dot color indicates the adjusted *P* value and dot size the gene ratio.

#### Data and code availability

Raw and processed single-cell and bulk RNA-sequencing data have been deposited in the Gene Expression Omnibus under accession [GSE insert]. Analysis code can be available upon request.

### Statistics

All details on statistical tests, replicates, etc. can be found within the figure captions.

For animal studies, a priori power analysis was conducted to determine the minimum number of animals required to detect a biologically meaningful effect while minimizing animal use. Sample size calculations were performed using estimates of effect size and variability derived from prior studies and pilot data. This approach ensured adequate statistical power while adhering to the principles of reduction.

For statistical analysis of tumor volume, killed tumor cells, and red object count, the time-weighted average (area under the volume-time curve, calculated using trapezoidal method) was calculated for each mouse tumor. Time-weighted averages using ANOVA of the time-weighted average of these values, then pairwise t-tests if the overall test was significant. The time-weighted averages were aggregated using the trapezoidal method. No p-value adjustments were made to adjust for inflated type 1 error rate. Survival curves were compared with pairwise log rank tests and response was evaluated by two-sample tests of proportions. Tumor response rate (i.e., tumor-free vs. tumor-bearing) was compared using a chi-square test then pairwise two-sample tests of proportions if the overall test was significant. Significance was assessed at the α = 0.05 level, and no adjustments were made to account for inflated type 1 error rate. Analysis was conducted using R version 4.3.1 (2023-06-16). Differences in primary and rechallenge cures were calculated via Fisher exact test. Mouse analyses were carried out in R v4.1.2.

Flow cytometry results are represented as scatter dot plots showing mean (bar) ± standard error of the mean. Each dot represents a single mouse tumor. A one-way ANOVA was calculated with Šίdák’s multiple comparisons test, α = 0.05 (GraphPad Prism v10.6; RRID:SCR_002798).

*Ex vivo* live-tumor imaging results of single CD8 T-cells and single tumor cells are represented as scatter dot plots showing mean (bar) ± standard deviation. Each dot represents a single cell. *Ex vivo* live-tumor imaging collagen results are represented as box and whisker plots showing median (bar), mean (dot) with minimum and maximum whiskers. Collagen fibers were quantified at the single fibril level. For both data types, a one-way ANOVA was calculated with Šίdák’s multiple comparisons test, α = 0.05 (GraphPad Prism v11.2; RRID:SCR_002798), *P* < 0.05 was considered significant (\**P* < 0.05, \*\**P* < 0.01, \*\*\**P* < 0.001, \*\*\*\**P* < 0.0001). Glass’s delta effect size was also calculated [(Mean Treatment Group – Mean Control Group) / Standard Deviation Control Group] where GΔ ≥0.75 is considered a large effect based on previous studies.

#### Statistical treatment of the single-cell data

Single-cell RNA-sequencing analyses were performed on pooled tumor samples representing 10–12 mice per treatment arm. Differential expression was assessed using the Wilcoxon rank-sum test with Bonferroni correction across all genes, and gene-set enrichment analyses used Benjamini–Hochberg-adjusted P values. CellChat communication probabilities for individual ligand-receptor pairs were assessed using the permutation test implemented in CellChat, whereas differences in inferred communication between treatment conditions were evaluated using the statistical approaches described above. Because tumors were pooled within each treatment arm, individual cells were not considered independent biological replicates, and treatment-associated transcriptional and communication analyses were interpreted as exploratory. Unless otherwise indicated, data are presented as mean ± SEM, with P < 0.05 considered statistically significant (*P < 0.05, **P < 0.01, ***P < 0.001, ****P < 0.0001). Analyses were performed in R.

